# A mechanism of bacterial nickel import

**DOI:** 10.64898/2026.12.04.770990

**Authors:** Sarah L. Mueller, Ciara Wallis, Jiayi Pan, Scarlett C. Cox, Simon H. J. Brown, Ben Corry, Emily J. Furlong

## Abstract

Nickel is an essential cofactor for the function of widely conserved bacterial enzyme families that drive metabolic and detoxifying processes required for virulence and fitness. In many bacteria, nickel transport across the inner membrane is mediated by Type I ATP-binding cassette (ABC) transporter systems. These systems are composed of five proteins: one periplasmic nickel binding protein, heterodimeric transmembrane domains and heterodimeric nucleotide binding domains. Here we present five experimentally determined structures of the Ynt nickel transport system from the uropathogen *Proteus mirabilis*, including a 2.1 Å cryogenic electron microscopy structure of the YntBCDE transmembrane complex. These structures uncover key residues involved in nickel binding within the transmembrane region of nickel ABC transporters and together with AlphaFold modelling, provide new insights into the mechanism for nickel transport across the bacterial inner membrane.

## INTRODUCTION

Nickel is essential for the function of at least nine fundamental bacterial enzyme families, including ureases, NiFe-hydrogenases and carbon monoxide dehydrogenases (1). As a result, nickel import is predicted to be essential for the ability of over 40 pathogenic bacterial species to cause disease (2) and this has already been confirmed in several pathogens such as *Proteus mirabilis*, *Klebsiella pneumoniae* and *Staphylococcus aureus* (3, 4). Given the low availability of nickel in host environments and its toxicity, bacteria have dedicated nickel transporters and tightly controlled nickel transport pathways (1). In many bacteria, nickel transport across the inner membrane is mediated by Type I ATP-binding cassette (ABC) transporter systems.

ABC transporters function by coupling hydrolysis of ATP to the transport of a substrate across a membrane. Type I ABC transporters are composed of an extra-cytoplasmic substrate binding protein (SBP), two transmembrane domains (TMDs) and two cytoplasmic nucleotide binding domains (NBDs). Previous structures of Type I ABC transporters have featured both hetero- or homodimeric TMDs, while it is rare for the NBDs to be heterodimeric. In contrast, nickel-specific Type I ABC transporter operons often have 2 NBD and 2 TMD encoding genes, suggesting both features are heterodimeric. The general Type I ABC transport cycle is considered to operate through an alternating-access mechanism, in which docking of the SBP and ATP binding and hydrolysis at the NTDs drives conformational changes in the TMDs, enabling the acquisition of the substrate from the SBP and its subsequent release into the cytoplasm (5). To date, structural studies of nickel ABC transporters have focused on the SBP. Nickel-binding SBPs belong to Cluster C, which are characterized by an extra sub-domain inserted between two lobes and retain a conserved overall architecture despite recognizing a wide variety of substrates including dipeptides (DppA), oligopeptides (OppA), heme (ShuT), and nickel (NikA) (6). Structures of nickel binding SBPs from *Escherichia coli* (*Ec*NikA) (7, 8), *Campylobacter jejuni* (*Cj*NikZ), *Brucella suis* (*Bs*NikA), *Yersinia pestis (YpYntA)* (9), *Staphylococcus aureus* (*Sa*NikA and *Sa*CntA) (10, 11), *Helicobacter pylori* (*Hp*CeuE) (12) and *Clostridium carboxidivorans* (*Cc*NikZ-II) (13) have been solved. Only five of these (*Ec*NikA, *Yp*YntA, *Sa*CntA, *Sa*NikA, *Cj*NikZ) have been captured in both the apo and metal-bound states. Additionally, there are no experimentally determined structures of entire nickel Type I ABC transporters, limiting understanding about how nickel is imported across the bacterial inner membrane.

Nickel import is essential for the pathogenicity of *Proteus mirabilis*, a bacterium that is frequently involved in catheter-associated urinary tract infections (CAUTIs). *P. mirabilis* is known for its ability to form urinary stones and crystalline biofilms because of its potent urease, the function of which is dependent on nickel (14). In *P. mirabilis*, YntABCDE is the primary nickel importer (Fig. 1A); with YntA being the SBP and YntB/C and YntD/E predicted to be TMDs and NBDs, respectively (Fig. 1B). Loss of YntA in this organism results in severe loss of fitness in a UTI model, suggesting that inhibition of nickel import could be a novel therapeutic strategy against *P. mirabilis* CAUTIs (3). Here, we present five experimentally determined structures from the *P. mirabilis* Ynt nickel transport system that, together with AlphaFold modelling, enable us to propose of a mechanism of Ni(II) import across the bacterial inner membrane.

**Fig. 1.**
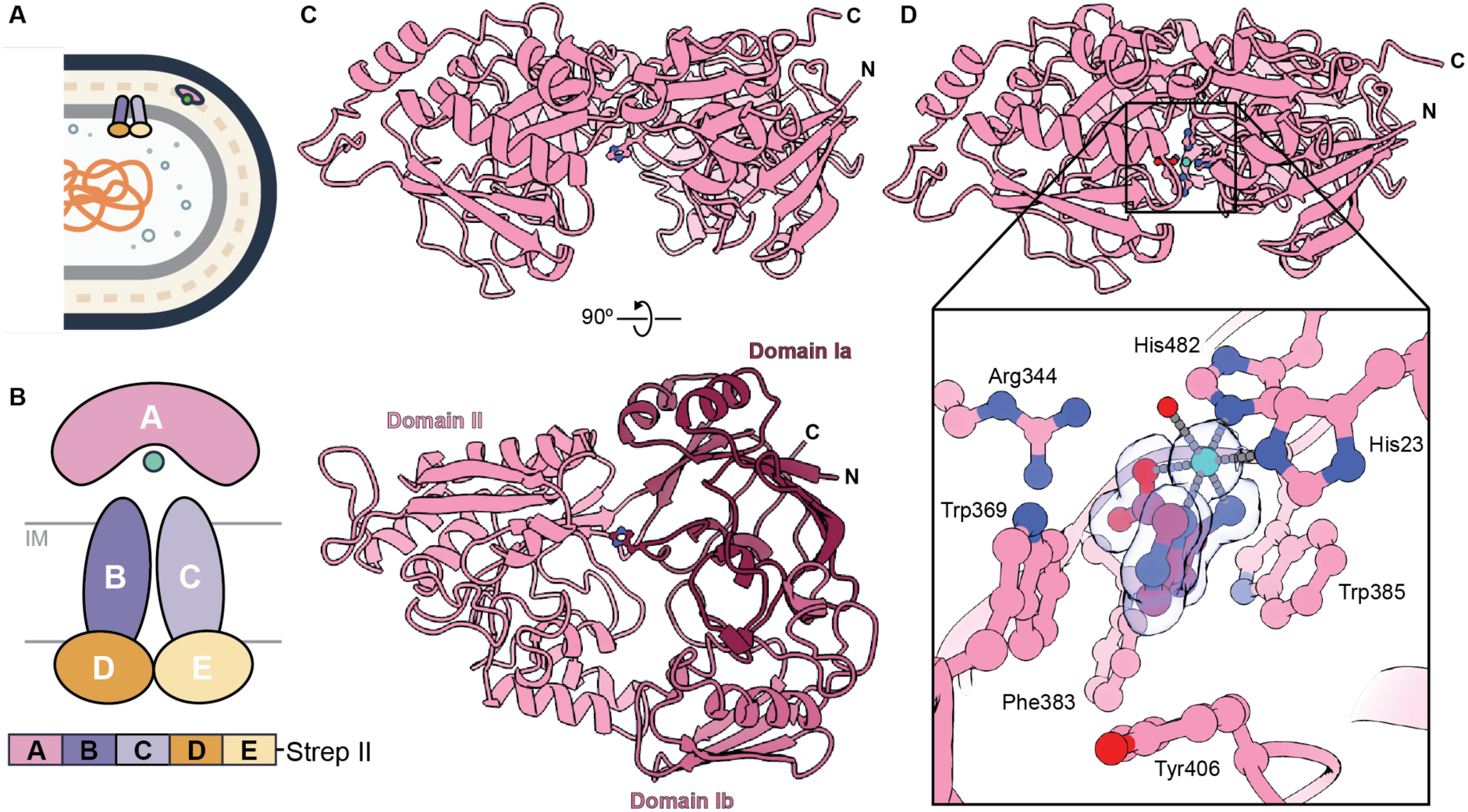
Overview of the Ynt Ni(II) transport system and crystal structures of *Pm*YntA. (A) The Ynt system is in the inner membrane of *P. mirabilis* and (B) consists of five proteins: one SBP, two TMDs and two NBDs. (C) The apo *Pm*YntA structure shown in cartoon representation, with the highly conserved His482 side chain shown in ball and stick representation. The lower image is coloured to indicate the location of the domains within *Pm*YntA. (D) Ni(L-His)-bound *Pm*YntA crystal structure shown in cartoon representation, with His482 and His23 side chains, the L-His ligand and Ni(II) shown in ball and stick representation. Inset: A close up of the Ni(II) binding site within *Pm*YntA, showing the metal (teal sphere) coordinated with octahedral geometry. The coordinated water molecule is shown as a red sphere and the L-His ligand is dark pink, while *Pm*YntA is light pink. The 2*m*F_o_-*D*F_c_ electron density map is displayed around the Ni(II) and L-His ligand, contoured at 1.0 σ.

## RESULTS

### Structural insights into Ni(II) binding by *P. mirabilis* YntA

Building on previous studies of Ni(II)-binding SBPs, we used protein X-ray crystallography to determine structures of *P. mirabilis* YntA in both the apo and Ni(II)-bound forms (Fig. 1C and D, Table S1). *Pm*YntA was purified from the periplasm, after recombinant expression of the protein-encoding region of the *ynt* operon in *E. coli* (Fig. S1A and B). Crystals of apo YntA grew within 3 days. Soaking experiments to introduce Ni(L-His)_2_, a previously determined substrate of the Ni(II)-binding SBPs (8, 15), were unsuccessful, however crystals of Ni(II)-bound YntA were grown by co-crystallizing the protein with Ni(L-His)_2_, using the same crystallization conditions for the apo structure, albeit after two months. X-ray diffraction experiments with apo YntA crystals resulted in data to 1.6 Å and crystals grown with Ni(L-His)_2_ diffracted to 1.25 Å. To solve both structures, molecular replacement with the AlphaFold2 *Pm*YntA model was used, however rounds of manual rebuilding were required for the Ni(II)-bound YntA structure.

Consistent with the characteristic fold of Ni(II) SBPs, YntA exhibits a two-domain architecture (domains I and II), with domain I further comprising two distinct sub-domains, designated Ia and Ib (Fig. 1C and D) (9, 13, 16). In the Ni(II)-bound YntA structure, the metal-binding site is located at the interface of the domains, where the Ni(II) ion is coordinated by two protein-derived histidine residues, His23 and His482 (domain Ia). The coordination sphere is further completed by a water molecule and three donor atoms from an L-His ligand: the carboxylate oxygen, α-amino nitrogen, and imidazole nitrogen. This arrangement establishes an octahedral coordination geometry around the metal ion, with coordination distances ranging from 2.1 to 2.2 Å (Fig. 1D). In addition to its direct coordination to Ni(II), the L-His ligand is further stabilized within the binding pocket through interactions with Arg344, Tyr406, Trp385, and Trp369, all of which are located in domain II. The apo YntA structure adopts an open conformation, whereas the Ni(II)-bound structure exhibits a closed conformation, in which the binding pocket closes around the Ni(L-His) complex. Morphing between the two structures, after secondary structure matching superposition in Coot (17), reveals a pronounced conformational rearrangement involving a two-stranded anti-parallel β-sheet, which connects domains Ia and II and facilitates their relative movement (Movie S1). During this transition, the two domains shift towards each other to close the binding pocket around the ligand and His23 moves towards the binding cleft to coordinate Ni(II). This method of substrate capture is often referred to as a “Venus flytrap” mechanism (18) with both lobes closing around the substrate.

Intriguingly, the *Pm*YntA-Ni(L-His) structure differs from its closest structurally characterized homologue, *Yp*YntA, despite sharing approximately 78% sequence identity (Fig. S1C and D). In the *Yp*YntA structure the Ni(II) is coordinated by two L-His ligands and His482 (Fig. S1E) (9). Additionally, the overall conformation of *Yp*YntA-Ni(L-His)_2_ resembles that of the apo-YntA structures (Fig S1D) (9). Together, these structural differences suggest that *Yp*YntA-Ni(L-His)_2_ represents the open-liganded conformation, whereas *Pm*YntA-Ni(L-His) adopts a closed-liganded conformation resulting in the displacement of one of the L-His ligands from the Ni(II) coordination sphere (19).

Inward-facing structure of *P. mirabilis* YntBCDE determined at 2.1 Å resolution

To investigate the structural basis for how Ni(II) passes through the bacterial inner membrane, cryo-EM was used to solve the structure of the *P. mirabilis* YntBCDE complex. The *ynt* operon was recombinantly expressed in *E. coli* and the YntBCDE complex was successfully purified in LMNG via a strep tag II on the C-terminus of YntE, without the addition of any ligands (Fig. S2 A and B). Throughout the purification, YntA was lost, suggesting this SBP does not stably interact with the heterotetrameric transporter complex, without the addition of ligands or stabilising mutations. Using cryo-EM, the structure of YntBCDE was determined to a global resolution of 2.1 Å (Fig. 2A and B, Fig. S2C). The arrangement of the TMDs and open nucleotide-free NBDs suggests the structure is in an inward-facing, resting state conformation. The two TMDs, YntB and YntC, are structurally similar (RMSD 2.8 Å, 192 residues aligned, 13.5% sequence identity), and each consist of six TM helices (Fig. 2C and D). The main structural difference in the TMDs lies in the N-terminal region, where YntB has an extended periplasmic loop between TM1 and TM2 (termed ‘P1’). The P1 loop is only partially resolved in the structure, suggesting it is flexible. Between YntB and YntC is the transport pore, which on the periplasmic side of the transporter, is blocked by hydrophobic residues (Fig. 2E), as seen in other inward-facing ABC transporter structures (20–22). TM3, 4 and 5 from both YntB and YntC line the pore region. Intriguingly, YntC contains a cluster of four histidine residues (His115, His141, His198 and His202) that are accessible to the pore and positioned just below the hydrophobic gating residues (Fig. 2F). At approximately the same position in the membrane, YntB has a glutamate residue (Glu261) pointing into the pore and YntC Lys144 points up towards the histidine cluster. Closer to the cytoplasmic side of the membrane, charged residues line the inner side of the TMDs.

**Fig. 2.**
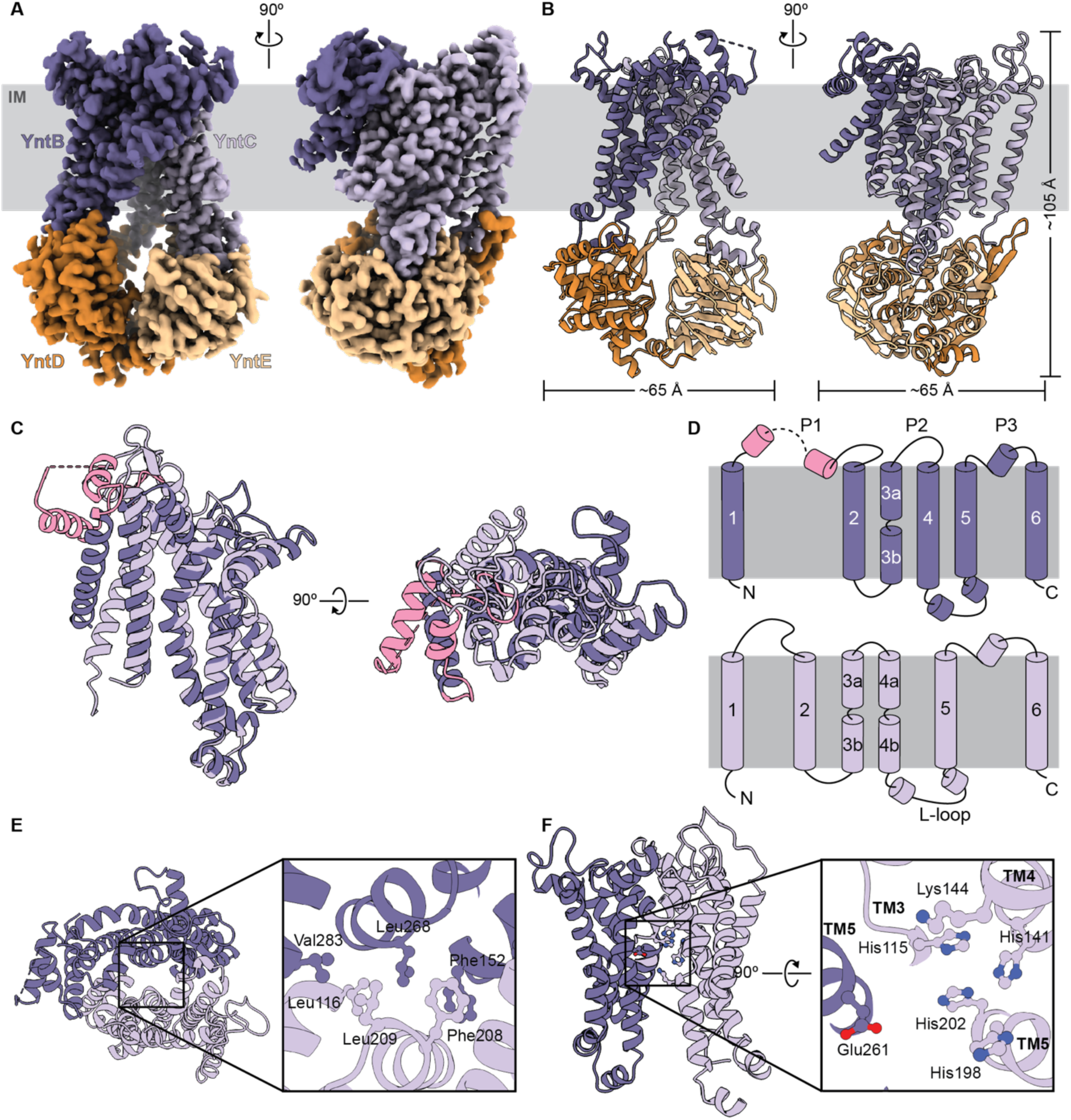
Cryo-EM structure of the YntBCDE complex. (A) DeepEMhancer (23) Cryo-EM map of YntBCDE and (B) YntBCDE atomic model in cartoon representation. YntB is shown in dark purple, YntC in pale purple, YntD in dark orange and YntE in wheat. (C) Structural alignment of YntB and YntC (RMSD 2.8 Å, 192 residues aligned), with P1 loop highlighted in pink. (D) Membrane topology diagrams of YntB and YntC, coloured as in (C), dashed lines represent areas of no density in the Cryo-EM map. (E) View of YntBC from the periplasm. Inset: close-up of the hydrophobic residues involved in gating, with the sidechains shown in ball and stick representation. (F) Cut-away membrane-aligned view of the TMDs. Inset: Close-up of the four YntC His residues, YntC Lys144 and YntB Glu261 that are positioned under the hydrophobic gating residues.

On the cytoplasmic side of the membrane, the TMDs contact the NBDs, YntD and YntE (Fig. 3A and B). YntB interacts with YntD and YntC interacts with YntE. These interactions are mediated by coupling helices, between TM4 and TM5 of each TMD. There are six hydrogen bonds between side chains of YntB and YntD, whereas only four between YntC and YntE. Intriguingly, YntD also contacts YntC, through an extended loop between two β-strands that contacts the N-terminus of YntC (Fig. 3C). Hydrogen bonds between the mainchain atoms and YntC Asn6 may stabilise this interaction. Overall, YntD and YntE share a similar fold (RMSD 1.9 Å, 188 residues aligned, 23.4% sequence identity) however, there are striking differences between the two NBDs (Fig. 3D). These include the extended loop of YntD that contacts the N-terminus of YntC and the long C-terminus of YntD that comprises of an extra β-strand and two short α-helices that contact YntE, so the two domains are not completely separated even in the inward-facing state. Both YntD and YntE contain the classical Walker A, B and Signature motifs common to ATPase proteins with a few variations in sequence between the domains (Fig. 3E, Fig. S3).

**Fig. 3.**
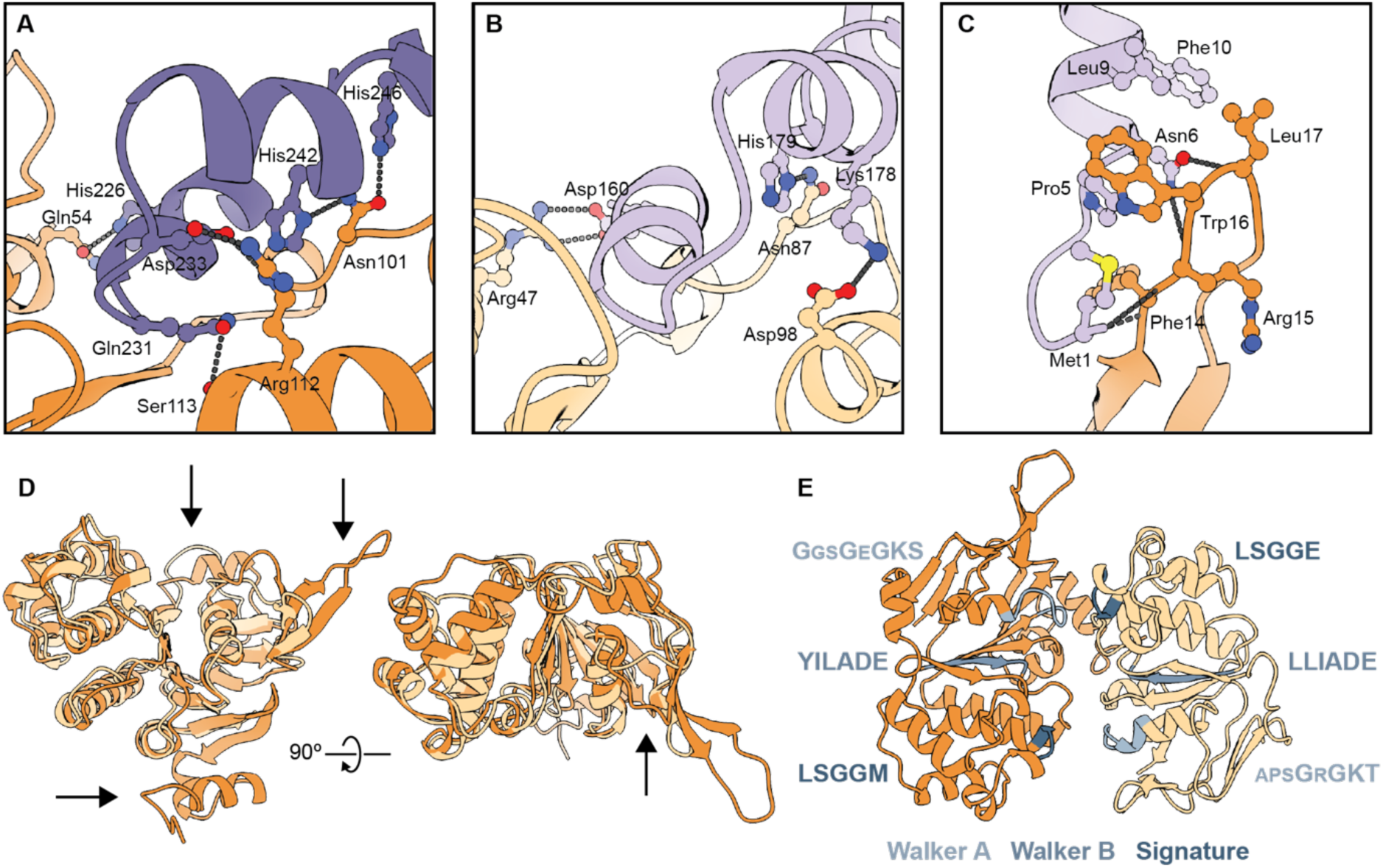
Nucleotide binding domains from the YntBCDE inward-facing structure. Close-up of the hydrogen bonding interactions between (A) YntB and YntD, (B) YntC and YntE, and (C) YntC and YntD. Models coloured as in Fig. 1. (D) Structural alignment of YntD and YntE (RMSD 1.9 Å, 188 residues aligned), with arrows indicating the key differences in the secondary structure of the domains. (E) YntD and YntE viewed from the membrane, with the positions of the conserved ATPase motifs highlighted in shades of blue.

### Nickel-bound YntABCDE and YntBCDE structures reveal a transmembrane Ni(II) binding site

To gain more insight into the nickel transport mechanism of the Ynt system, we trapped the YntBCDE complex with SBP YntA and Ni(II). To achieve this, YntD E172Q and YntE E149Q mutations were made to slow ATP hydrolysis (20), and the purified protein was incubated with 0.5 mM Ni-(L-His)_2_, 1 mM ATP and 2-fold molar excess of pure YntA. Size exclusion chromatography was used to separate the YntABCDE complex from YntBCDE and free YntA (Fig. S4A and B). Using cryo-EM, the structure of YntABCDE was determined to 3.5 Å global resolution (Fig. 4A and B, Table S2, Fig. S4C). In this structure YntA is engaged with both YntB and YntC. The two helices of the YntB P1 loop are well resolved and stabilised through interactions with YntA domains Ib and II. Domain Ia of YntA mostly engages with YntB and there are contacts between YntC and domain II (Fig. 4A and B). Though some side chain positions are not well defined, several charged amino acids are within close proximity of each other suggesting that hydrogen bonding interactions between YntA and YntB/C stabilise the complex. The positions of transmembrane helices 3, 4 and 5 within YntB and YntC are substantially different from their positions in the YntBCDE structure and open toward YntA, suggesting the YntABCDE structure is in the outward-open conformation (Fig. 4C). In addition, the NBDs have completely dimerised and density for nucleotides is present (Fig. 4D and E). Due to the moderate resolution the identity of the bound nucleotides is ambiguous, but it was found that ADP fitted better to the density than ATP. The presence of ADP could be due to the hydrolysis of the ATP stock prior to the experiment or hydrolysis of ATP by the Ynt complex. Upon analysis of the map, it was clear that extra density links the cluster of four YntC His residues in the translocation pore (Fig. 4F). Given the addition of Ni(L-His)_2_ in the experiment, we modelled Ni(II) in this extra density. The density indicates there is coordination of Ni(II) by His141, 198, and 202 and these residues have been modelled within approximately 2.1 Å of the metal ion. The density for His115 is slightly further away, but this residue has been modelled within 2.3 Å of Ni(II), very close to the distance often observed for Ni(II) coordination by His residues (24). While optimising the cryo-EM conditions for the YntABCDE complex, we resolved a 3.25 Å structure of the inward-facing YntBCDE complex bound to Ni(II) (Fig. S5, Fig. S6A and B, Table S2), which we propose represents a state of the complex after ATP hydrolysis and dissociation of YntA. In this structure, extra density also links the four YntC His residues in the translocation pore and all His residues are modelled within 2.1 Å of the Ni(II) (Fig. S6C). In both the YntABCDE and YntBCDE-Ni(II) structures, His198 and His115 are positioned axially, approximately 180° relative to each other, and His202 and His141 occupy two equatorial sites, with approximately 90° between them. Density corresponding to coordinated L-His ligands was not found in either structure. Other ligands, such as water, may occupy other coordination sites to form an octahedral geometry, but possibly due to the moderate resolution of the maps, no density for additional ligands was observed.

**Fig. 4.**
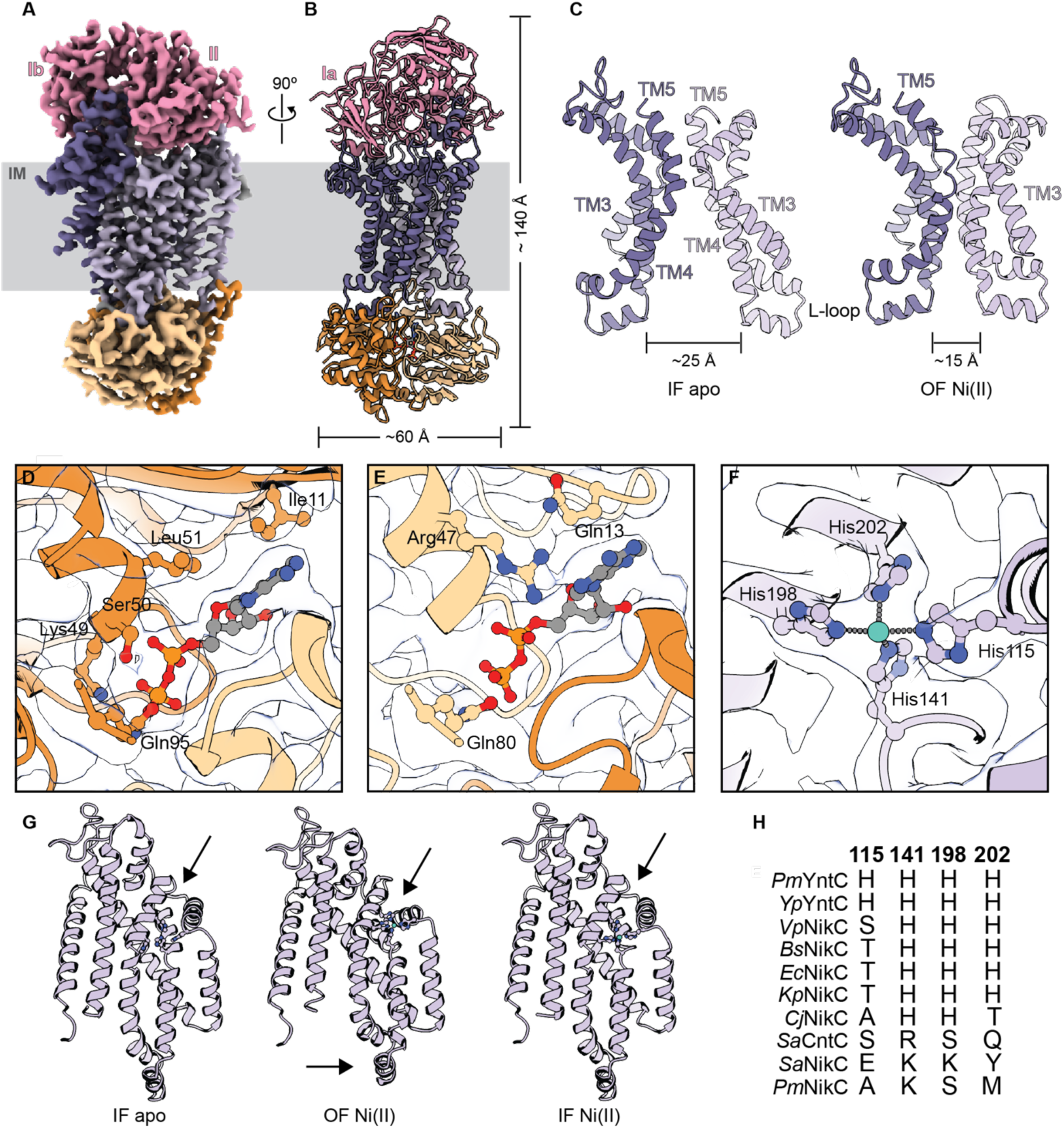
Cryo-EM structure of the YntABCDE complex with ligands. (A) CryoSPARC auto sharpened Cryo-EM map and (B) atomic model of the YntABCDE complex. YntA is coloured as in Fig. 1 and YntBCDE are coloured as in Fig. 2. Domains of YntA are labelled. (C) Conformational changes of TM3, 4 and 5 in YntB and C between the inward-facing and outward-facing states. Close-ups of the binding position of ADP in the (D) YntD and (E) YntE nucleotide binding sites and (F) of Ni(II) (teal) in YntC. Density is overlaid on the models. (G) Transition of the nickel-binding YntC His residues throughout the three cryo-EM structures. Arrows indicate the location of the His residues/Ni(II) and the movement of the coupling helix (H) Conservation of the YntC nickel-binding His residues across other identified Ni(II) Type I ABC transporters.

Given their position on transmembrane helices 3, 4 and 5 of YntC, the cluster of His residues move together as the transporter transitions from the inward to the outward state and returns (Fig. 4G). This suggests that the His residues can stay coordinated to the Ni(II) throughout the ATP hydrolysis-induced conformational changes of the transporter. As these residues may play an important role in the nickel transport cycle of Ynt, we investigated their conservation in 9 other identified nickel ABC transporters (Fig. 4H, Fig. S7). His115 was only found in *Yersinia pestis* YntC, His141 and His198 were conserved in 6 of the other transporters and His202 was conserved in 5. Intriguingly, none of the histidines were conserved in the *P. mirabilis* Nik transporter, which has been shown to transport nickel ions under high nickel concentrations (3). Where His141 was not conserved, the residue was replaced with other positively charged amino acids (Arg or Lys) and His198 was replaced with positively charged or polar amino acids (Lys or Ser).

### YntB P1-loop occludes the substrate-binding cavity and may facilitate nickel transfer

Comparison between the YntA crystal structures and the cryo-EM structure of YntABCDE, revealed that the YntA within the complex is in an open conformation (Fig. 5A). As expected, no ligands are bound in complexed YntA and instead the P1 loop of YntB is inserted between domain Ib and II of YntA (Fig. 5B and C). The insertion of this loop blocks the YntA cavity and may be a mechanism to stop Ni(II) from escaping back into the periplasm. Additionally, YntB Ser45, which is positioned in the middle of the P1 loop, comes in close (∼5 Å) proximity of YntA His482, one of the residues that coordinates Ni(II) in the ligand-bound YntA crystal structure. This suggests that the P1 loop may also have a role in ligand displacement and in combination with the attracting forces of the YntC His cluster, removes the Ni(II) and the remaining His ligand from YntA. Studies of other Type I ABC transporters, particularly the di/oligopeptide transporters Dpp (20, 25) and Opp (26), which belong to the same family as Ni(II) ABC importers, have also suggested that the P1-loop has a role in blocking ligand escape or encouraging ligand displacement in these systems.

**Fig. 5.**
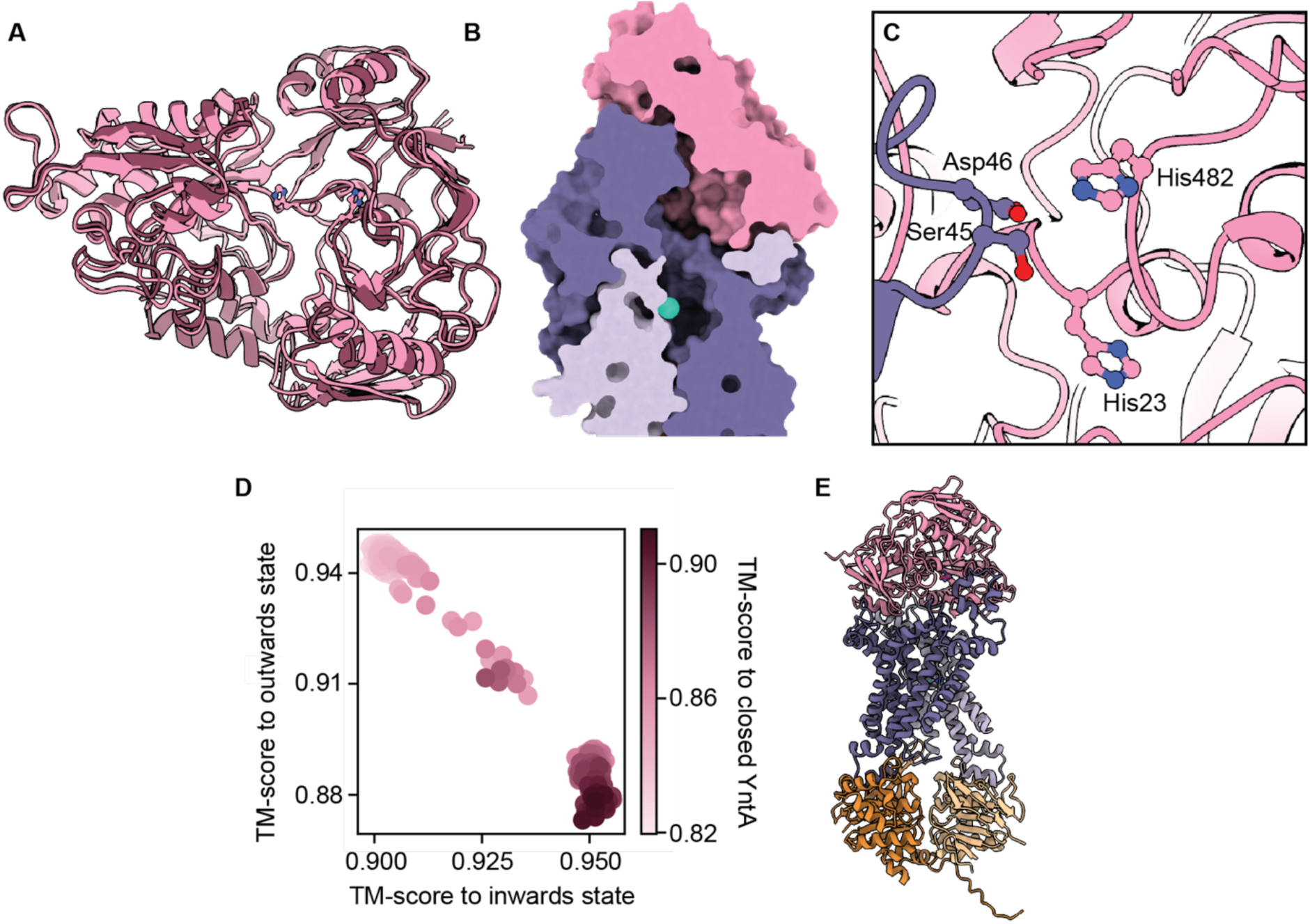
Interaction of YntA with the transmembrane domains. (A) Structural alignment of the YntA apo crystal structure (dark pink) with the YntA cryo-EM structure (light pink) (RMSD 1.3 Å, 491 residues aligned). (B) Cut-away image of the YntABC structure in surface representation, revealing the cavity within the complex that is blocked off from the periplasm. The position of the Ni(II) is indicated by the teal sphere. (C) Close-up of the interaction between the YntB P1 loop and YntA. (D) TM-score distributions of AlphaFold3 predicted structures of the YntABCDE complex, relative to experimentally determined inward- and outward-facing conformations. Data from all seven ligand conditions were combined, and the individual datapoints are coloured according to the TM-score of YntA in each predicted complex relative to the experimentally determined closed conformation of YntA. (E) AlphaFold3 YntABCDE model with the most similarity to the experimentally determined closed YntA structure. Model is coloured as in previous figures.

### AlphaFold modelling suggests inward-facing YntBCDE engages ligand-bound YntA

We were curious about how the YntBCDE transporter might initially recognise the ligand-bound closed conformation of YntA and if the nucleotide driven YntBCDE conformational changes also play a role in the opening of YntA. To investigate this, we used AlphaFold3 to generate 3,500 models in the presence of different ligand combinations, including; Ni(II), L-His, Mg(II) and ATP or ADP. We analysed the similarity of these generated models to both the YntA crystal structures and the Ynt(A)BCDE cryo-EM structures. Whenever ADP/ATP molecules were added, only models that are in the outward-facing state were generated (Fig. S8, Fig. S9). When the models were generated without ligands or with Ni(II) or Ni(II) and L-His, models in the inward-facing state were also produced (Fig. S8, Fig. S9). Across the 3,500 models we observed a trend where YntA was in a more open conformation when bound to an outward-facing model and in a more closed conformation when bound to an inward-facing model (Fig. 5D). A morph between the outward-facing YntABCDE cryo-EM structure and the AlphaFold3 model with the highest similarity to the closed YntA structure (Fig. 5E, Movie S2), reveals that as the TMDs expand from inward- to outward-facing, so does YntA. This suggests that the closed YntA initially engages with the inward-facing transporter and as it transitions to outward-facing, YntA opens allowing the insertion of the YntB P1 loop. Intriguingly, the similarity scores between the AlphaFold3 YntA models and the closed YntA structure are lower than those between the AlphaFold3 models and the open YntA structure (Fig. S10). This suggests that AlphaFold3 could not model the completely closed YntA ligand-bound structure, which may indicate that the YntA must open slightly to engage with YntBCDE or the actual initial interaction between the closed YntA and YntBCDE cannot be modelled by AlphaFold3.

## DISCUSSION

In this study, we determined crystal structures of *P. mirabilis* YntA in both the apo and Ni(II)-bound form and the first 3 cryo-EM structures of a nickel ABC transporter, including YntABCDE and YntBCDE with and without Ni(II) bound. These structures together with AlphaFold modelling allow us to propose a mechanism of how Ni(II) is transported across the bacterial inner membrane by Type I ABC transporters (Fig. 6). Specifically, YntA binds the substrate Ni(L-His)_2_ and in the process of closing, displaces one of the L-His ligands. Based on the experimentally determined structures and AlphaFold3 modelling, we propose that the closed, nickel-bound form of YntA initially engages with the inward-facing YntBCDE transporter and the binding of ATP promotes NBD dimerization which drives the conformational change of the TMDs into the outward-facing state. During this process YntA fully opens and the P1-loop of YntB inserts into the YntA cleft to block Ni(II) escape into the periplasm and fully displace the Ni(II) and L-His ligand. The four YntC His residues in the translocation pathway capture the freed Ni(II). The hydrolysis of ATP then drives the YntBCDE back to the inward-facing state and the nucleotides and YntA dissociate from the complex, with the Ni(II) still bound. Finally, Ni(II) is released and the transporter is returned to the resting state.

**Fig. 6.**
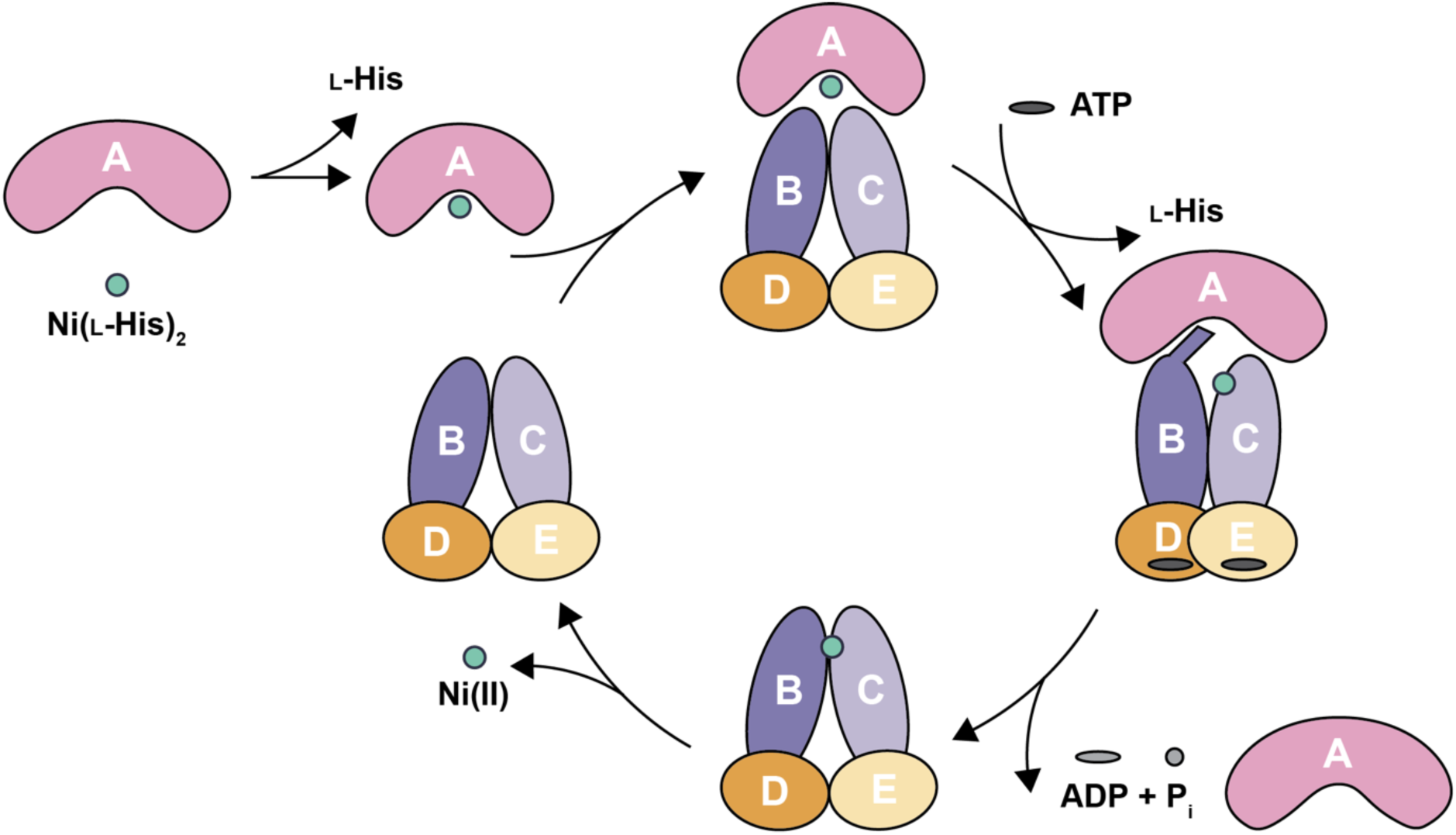
Schematic of the proposed mechanism of Ni(II) transport by Ynt. Briefly, YntA (pink) captures a Ni(L-His)_2_ complex (teal) and closes to displace one His ligand, before being recognised by the inward-facing, resting state of the YntBCDE transporter (purple/orange). ATP binding induces a conformational change of the transporter to the outward-facing state, allowing the YntB P1 loop to insert into YntA and the Ni(II) to be displaced and captured by the His residues in YntC. ATP is hydrolysed, driving the return of the transporter to the inward-facing state before ADP, P_i_ and YntA are released. Ni(II) would then be released from the YntBCDE translocation pathway to return the YntBCDE transporter to the resting state.

Given the moderate resolution of the YntABCDE and YntBCDE-Ni(II) structures, the exact coordination sphere of the Ni(II) in the membrane region could not be determined, but as no extra density is visible, it is likely that the L-His ligand is no longer bound to the Ni(II) during membrane transport and suggests a free Ni(II) is released on the cytoplasmic side of the membrane. As nickel can have toxic effects in the bacterial cytoplasm, an important outstanding question is whether and how nickel release by the transporter is coordinated with capture by nickel chaperones such as HypA and UreE.

The proposed Ynt transport mechanism is aligned with the general alternating-access mechanism of ABC transporters and is particularly similar to the related oligo/dipeptide importers, but the presence of a nickel binding site in the transmembrane region is a distinct feature of the Ynt system, which may enable further classification of transporters within this sub-family. This binding site may also be conserved across other nickel ABC transporters, with 6/9 YntC homologues analysed containing at least 2 of the translocation pathway His residues. Further work is required to determine whether the substituted amino acids in the YntC homologues can also coordinate Ni(II) or if a Ni(II)-ligand complex is bound instead. Previous work has shown that nickel SBPs can bind other metal complexes. Whether other metals can be transported across the membrane by these systems is yet to be thoroughly investigated, along with the determinants of specificity.

Overall, our work on the *P. mirabilis* Ynt transport system expands the knowledge of Type I ABC importers and bacterial transition metal import. The presented structures lay the foundation for further studies including work towards inhibition of nickel import for the treatment of *P. mirabilis* driven CAUTIs or infections caused by other bacteria.

## MATERIALS AND METHODS

### Plasmid construction and mutagenesis

The *ynt* operon was amplified from *P. mirabilis* ATCC 12453 genomic DNA (ATCC) with the Q5 Master Mix (New England Biolabs (NEB)). The amplicon was then inserted into a modified version of pETStrepIITEVLIC (Addgene) after the ribosome binding site and before the Strep-tag II, using the NEBuilder HiFi Assembly Master Mix (NEB). The pETStrepIITEVLIC cloning vector (1R) was a gift from Scott Gradia (Addgene plasmid #29664; http://n2t.net/addgene:29664; RRID:Addgene_29664). Cloning was performed following the manufacturer’s instructions, and the assembled plasmid was transformed into *E. coli* Turbo (NEB) cells, before being purified with the Monarch mini-prep kit. The pYntABCDE-StrepII expression construct encoded a C-terminal Strep-tag II in-frame with the *yntE* gene. ATP hydrolysis mutations were introduced into the pYntABCDE-StrepII expression construct using the Q5 Site-Directed Mutagenesis workflow (NEB), to generate pYntABCD(E172Q)E(E149Q)-StrepII. Primers used for cloning and site-directed mutagenesis are listed in Table S3. The sequences of all constructs were confirmed by whole plasmid Nanopore sequencing (Plasmidsaurus or Biomolecular Resource Facility, John Curtin School of Medical Research).

### Protein expression and purification

Protein expression was performed in *E. coli* Lemo21(DE3) cells (NEB) from pYntABCDE-StrepII or pYntABCD(E172Q)E(E149Q)-StrepII where indicated. Starter cultures were grown overnight in LB medium supplemented with kanamycin (50 μg mL⁻¹) and chloramphenicol (34 μg mL⁻¹). These cultures were used to inoculate expression cultures of LB or TB medium (1:100), which contained the same antibiotics and were grown at 37°C, 180 rpm. Protein expression was induced at an OD_600_ of approximately 2.5 by the addition of IPTG (0.5-1 mM), after which cultures were incubated at 25°C for 3.5-4 h then harvested by centrifugation.

YntA was purified from the periplasm by osmotic shock as described previously (27). Briefly, cells were resuspended in hypertonic buffer (100 mM Tris/HCl pH 7.5, 0.5 M sucrose, 1 mM EDTA) supplemented with lysozyme (110 μg mL⁻¹), incubated on ice for 10 min, and diluted four-fold with hypotonic buffer (50 mM Tris/HCl pH 7.5, 0.25 M sucrose, 0.5 mM EDTA). After incubation on ice for 20 min, the periplasmic fraction was recovered by centrifugation (10,000 × g, 25 min). YntA was enriched by sequential ammonium sulfate precipitation (28), first at 60% saturation and subsequently at 90% saturation. The protein was resuspended in 20 mM Tris/HCl pH 7.5, 150 mM NaCl, buffer exchanged into 40 mM Tris/HCl pH 7.5, and purified by anion-exchange chromatography using a HiTrap Q column (Cytiva). Protein-containing fractions were concentrated and further purified by size-exclusion chromatography (SEC) on a Superdex 200 Increase 10/300 GL column (Cytiva) equilibrated in 20 mM Tris/HCl pH 7.5, 150 mM NaCl. Purified YntA was concentrated to 23 mg mL⁻¹, flash frozen, and stored at −80°C.

For purification of wild-type YntBCDE, cell pellets were resuspended in 40 mM Tris/HCl pH 7.5, 150 mM NaCl supplemented with protease inhibitor cocktail (Sigma-Aldrich) and DNase I (Roche), and lysed using an Emulsiflex C3 homogeniser (Avestin). Cell debris was removed by centrifugation (20,000 × g, 20 min) and membranes were collected by ultracentrifugation (180,000 × g, 2 h). Membranes were solubilised in buffer containing 0.5% (w/v) lauryl maltose neopentyl glycol (LMNG) for 2 h at 4°C and insoluble material was removed by ultracentrifugation (180,000 × g, 1 h). Solubilised protein was purified by Strep-Tactin XT affinity chromatography (IBA Lifesciences), washed with buffer containing 20 mM Tris/HCl pH 7.5, 150 mM NaCl, and 0.05% LMNG, and eluted with 100 mM Tris/HCl pH 8.0, 150 mM NaCl, 50 mM biotin and 0.05% LMNG. Eluted protein was concentrated using 100-kDa molecular weight cut-off centrifugal concentrators (Millipore) and further purified by SEC using a Superdex 200 Increase 10/300 GL column (Cytiva) in 20 mM Tris/HCl pH 7.5, 150 mM NaCl containing 0.003–0.005% LMNG. SDS-PAGE analysis indicated that YntA largely dissociated during purification of the wild-type transporter complex.

To stabilise the YntABCDE complex, the ATP hydrolysis mutant, YntABCD(E172Q)E(E149Q), was expressed in TB medium supplemented with 100 μM NiCl₂ and purified as described above. Following affinity purification, the protein was exchanged into 20 mM Tris/HCl pH 7.5, 150 mM NaCl, 0.003% LMNG using a PD-10 desalting column (Cytiva). Purified transporter was incubated with 0.5 mM Ni(L-His)₂, 1 mM ATP, and a two-fold molar excess of YntA for 40 min at 295 K before SEC on a Superdex 200 Increase 10/300 GL column (Cytiva) equilibrated in the same buffer supplemented with 0.1 mM Ni(L-His)₂. Fractions containing the assembled YntABCDE complex were pooled and concentrated.

For preparation of the sample that led to the nickel-bound YntBCDE structure, the double ATPase mutant YntABCD(E172Q)E(E149Q) was expressed and purified as described for wild-type YntBCDE. Fractions showing high YntA content within the YntABCDE transporter complex, as assessed by SDS-PAGE, were pooled and concentrated to 17 mg mL⁻¹, flash frozen, and stored at −80°C.

Protein concentrations were determined from absorbance at 280 nm using the theoretical extinction coefficient calculated with ProtParam (29).

### Crystallisation and crystallographic structure determination

Initial YntA crystallisation experiments were performed using the vapor diffusion method with commercial screens (Shotgun1, CrystalScreen HT) and a Formulatrix NT8 microfluidics protein crystallisation robot. Purified YntA at concentrations of 11 mg mL^-1^ and 20 mg mL^-1^ was mixed 1:1 with reservoir solution (150 nL/150 nL) on MRC-2 96-well plates (SWISSCI) and incubated at 20°C. After 1–3 days small needle-shaped crystals formed in various conditions and were optimised in hanging drop crystallisation plates (Hampton Research, VDR with sealant) by varying the crystallisation conditions systematically. Well-shaped crystals formed in conditions with 1 M HEPES pH 7.8, 27% Polyethylene glycol 4000 and were processed into a seed stock (30) that was used to ensure consistent growth of large uniform crystals. Well diffracting crystals of YntA were reproducibly achieved in hanging drop crystallisation plates using 1 μL reservoir solution, 0.75 μL protein (10 mg/mL) and 0.25 μL seed stock (1:100 diluted) equilibrated over 500 μL reservoir solution 1 M HEPES pH 7.8, 24% Polyethylene glycol 4000. Crystals appeared after 12-48 h. YntA-Ni(L-His) crystals were obtained by adding 3-fold molar excess of Ni(L-His)_2_ to the protein and incubating for 1 h prior to setting up crystallisation plates with the same conditions that resulted in apo YntA crystals. Crystals of YntA-Ni(L-His) appeared between 2–6 months. Soaking of apo YntA crystals with metal solution was also attempted, but the process caused the crystals to break. Crystals were transferred to cryoprotectant solution made of 10% glycerol, 10% ethylene glycol and 80% reservoir solution before flash freezing in liquid nitrogen.

Data were collected on the MX2 beamline at the Australian Synchrotron equipped with an Eiger 16M detector (Dectris). Data was automatically indexed and scaled at Synchrotron beamline using XDS (31) and Aimless (32). Molecular replacement was performed using Phaser (33) with the AlphaFold3 (34) model of *Pm*YntA as a starting model. The model was manually rebuilt in the graphics program Coot (17) and refined using phenix.refine (35). For the YntA-Ni(L-His) structure, the AlphaFold model was used for molecular replacement as a starting point and was further rebuilt iteratively using a combination of AutoBuild (36) from the PHENIX (37) software package and manual alteration in Coot (17). The final model was refined using phenix.refine (35). Ligands were placed in Coot using the compound dictionary file defined by phenix.eLBOW (38). Data processing and model refinement statistics are presented in Table S1.

### Cryo-EM sample preparation and data collection

Three microliters of purified YntBCDE at 4 mg mL⁻¹ and YntABCDE at 2 mg mL⁻¹ were applied to glow discharged (240 s at 15 mA (PELCO easiGLOW)) UltrAuFoil R1.2/1.3 300-mesh grids. For the YntBCDE-Ni(II) sample generation, frozen YntABCD(E172Q)E(E149Q) was thawed and diluted to 5 mg mL⁻¹ with SEC buffer supplemented with ATP, Ni(L-His)₂, and MgCl₂ to final concentrations of 2 mM, 0.5 mM, and 3 mM, respectively. After 1 h, 3 μL of sample was applied to glow discharged (60 s at 15 mA (PELCO easiGLOW)) Quantifoil Cu R1.2/1.3 300-mesh grids.

All grids were vitrified in liquid ethane using a Vitrobot Mark IV (Thermo Fisher Scientific) operated at 10°C and 100% humidity, with a 30 s wait, 5-6 s blot time and blot force set between 5 and 15. For the YntBCDE and YntBCDE-Ni(II) structures, data were collected on a 300 kV Titan Krios microscope equipped with a Gatan BioQuantum energy filter (with a 15 eV slit) and K3 direct electron detector. For the YntABCDE structure, data were collected on a 200 kV Talos Arctica microscope equipped with a Falcon 3 detector. Additional data collection details for each structure are listed in Table S2. For all structures, cryo-EM data were collected using EPU (Thermo Fisher Scientific).

### Cryo-EM data processing

Cryo-EM data were processed in cryoSPARC v4.2.1 (39). Movie frames were corrected for beam-induced motion using Patch Motion Correction and contrast transfer function (CTF) parameters were estimated using Patch CTF Estimation. Particles were initially selected by blob and then template-based picking and subjected to iterative rounds of 2D classification to remove junk and damaged particles.

For the YntBCDE dataset, 16,713 motion-corrected micrographs yielded 6,712,848 extracted particles. Following iterative particle cleaning and classification, 879,010 particles were refined to produce a reconstruction at 2.14 Å resolution (Fig. S2).

For the YntABCDE dataset, 1,202 micrographs yielded 369,334 particles. Successive rounds of 2D classification, ab initio reconstruction, heterogeneous refinement, and non-uniform refinement resulted in a final reconstruction at 3.47 Å resolution from 34,373 particles (Fig. S4).

For the YntBCDE-Ni(II) dataset, 14,247 micrographs yielded 5,342,680 particles. Owing to substantial particle heterogeneity and sample contamination, particle cleaning relied primarily on iterative heterogeneous refinement, 3D classification, and non-uniform refinement rather than extensive 2D classification. Refinement of the final particle subset comprising 94,990 particles produced a reconstruction at 3.25 Å resolution (Fig. S5).

DeepEMhancer (23) was used to generate the map shown in Fig. 2 to improve visualisation.

### Cryo-EM model building and refinement

Initial atomic models were generated using either AlphaFold3 predictions (34) or previously determined structures from this study. Models were docked into CryoSPARC sharpened cryo-EM maps using the Dock in Map function in PHENIX (37) and refined through iterative cycles of real-space refinement in PHENIX (37) and manual rebuilding in Coot (17). Further model optimisation was performed using ISOLDE (40) implemented in ChimeraX (41) before a final round of real-space refinement in PHENIX.

For the YntBCDE structure, an AlphaFold3 model was used as the starting model. For the YntABCDE complex, the independently determined YntA and YntBCDE structures were docked into the cryo-EM density and refined as described above. ADP ligands and Ni²⁺ ions were modelled into well-defined density where appropriate. For the YntBCDE-Ni(II) structure, the YntBCDE model was used as the initial template and a Ni²⁺ ion was incorporated during the final stages of refinement. Model statistics are summarised in Table S2. Structural alignments were performed in Coot (17).

### AlphaFold3 modelling

The amino acid sequences of *P. mirabilis* ATCC 12453 YntA, YntB, YntC, YntD, and YntE were obtained from the ATCC genome sequence. Structures of the YntABCDE complex were predicted using a local installation of AlphaFold3 (34) on the Gadi supercomputer at the National Computational Infrastructure (NCI), Australia.

To investigate whether different ligand and nucleotide conditions influence the predicted conformations of YntABCDE, structures were generated under seven ligand conditions (**Table 1**). For each condition, 500 structures were generated using 100 random seeds, with five structures generated per seed, yielding a total of 3,500 predicted structures. An additional 150 models of YntA only in the absence of ligands were predicted to assess whether additional conformational states of YntA were sampled in the absence of YntBCDE (Fig. S10). The YntA only models were generated using 30 random seeds, with five structures generated per seed.

**Table 1.** Ligand conditions in AlphaFold3 predictions of the YntABCDE complex. YntABCDE structures were predicted in the absence or presence of combinations of Ni(II), Mg(II), ADP, ATP, and L-histidine (L-His).

| **Protein complex** | **Ligands present** | **Structures predicted** |
|---|---|---|
| YntABCDE | No ligands | 500 |
| YntABCDE | 2 Mg(II), 2 ADP, 1 Ni(II) | 500 |
| YntABCDE | 2 Mg(II), 2 ADP, 1 Ni(II), 1 L-His | 500 |
| YntABCDE | 2 Mg(II), 2 ATP, 1 Ni(II) | 500 |
| YntABCDE | 2 Mg(II), 2 ATP, 1 Ni(II), 1 L-His | 500 |
| YntABCDE | 1 Ni(II) | 500 |
| YntABCDE | 1 Ni(II), 1 L-His | 500 |

To assess the similarity of predicted conformations to our experimentally determined Ynt structures, template modelling (TM) scores were calculated using US-align (42), with the -mm 2 and -ter 1 options for multimeric structure alignment. TM-scores were normalised to the length of the experimentally determined reference structure. Predicted structures were compared with the closed conformation of YntA (PDB ID: 43ML), the inward-facing YntBCDE (PDB ID: 43MM) and outward-facing YntABCDE (PDB ID: 45FY) structures, and the open conformation of YntA, extracted from the outward-facing YntABCDE structure (PDB ID: 45FY).

For comparisons involving YntA, the YntBCDE subunits were excluded from both the experimentally determined and AlphaFold3-predicted structures prior to alignment. Conversely, for comparisons involving YntBCDE, YntA was excluded from both the experimentally determined and predicted structures prior to alignment. TM-score distributions were analysed and visualised in Python using Matplotlib (43) and Seaborn (44).

Information on all predicted structures of YntABCDE and YntA only, including calculated TM-scores, average predicted local distance difference test (pLDDT) scores, inter-chain predicted template modelling (ipTM) scores, and conformational state assignments, are provided in Data S1-2.

To investigate the predicted ligand-binding positions, structures from each ligand condition were visualized and structurally aligned using Visual Molecular Dynamics (VMD) (45). The WMC PhysBio Clustering program (46) was used to cluster the positions of non-protein atoms using a distance cutoff of 1 Å, and a representative structure from the top-ranked cluster was visualized for each condition.

### Sequence alignments

Amino acid sequences of selected YntA and YntC homologues were obtained from UniProt. Multiple sequence alignments and pairwise sequence alignments were generated in Jalview (47) using Clustal Omega (48) and the BLOSUM62 scoring matrix (49), respectively. The alignments were manually inspected in Jalview, and sequence names were simplified for presentation. Conserved and similar residues were visualised using the Percentage Identity colouring scheme. Secondary structure elements of *Pm*YntC were visualised in ESPript 3 (50) using the experimentally determined *Pm*YntBCDE structure. Transmembrane helices were assigned based on the structure and mapped onto the corresponding sequence alignments.

## DATA AVAILABILITY

Atomic models and structure factors for the *Pm*YntA and *Pm*YntA-Ni(L-His) crystal structures have been deposited to the PDB under the codes 43MK and 43ML, respectively. The cryo-EM maps and models for *Pm*YntBCDE, *Pm*YntABCDE with ligands and *Pm*YntBCDE with Ni(II) have been deposited to the PDB and EMBD with the codes: 43MM, EMD-81990; 45FY, EMD-83238; 45FZ, EMD-83239.

## ACKNOWLEDGEMENTS

This research was undertaken in part using the MX2 beamline at the Australian Synchrotron, part of Australian Nuclear Science and Technology Organisation, and made use of the Australian Cancer Research Foundation (ACRF) detector. This research was undertaken with the assistance of resources and services from the National Computational Infrastructure (NCI) supported by the Australian Government, under project g15, accessed through the national Merit Allocation Scheme (NCMAS) and Australian National University Merit Allocation Scheme (ANUMAS). The authors acknowledge the use of the Australian National University (ANU) crystallisation facility, the University of Wollongong Cryogenic Electron Microscopy Facility at Molecular Horizons, the ANU Centre for Advanced Microscopy, the ANU Biomolecular Resource Facility and Plasmidsaurus. Molecular graphics and analyses were performed with UCSF ChimeraX, developed by the Resource for Biocomputing, Visualisation, and Informatics at the University of California, San Francisco. E.J.F.’s laboratory and S.L.M.’s salary was supported by an ANU Futures Award. This research was conducted by the Australian Research Council Industrial Transformation Training Centre for Cryo-Electron Microscopy of Membrane Proteins for Drug Discovery (IC200100052).

## Author contributions

S.L.M., B.C. and E.J.F. designed research; S.L.M., C.W., S.C.C. and S.H.J.B. performed research; S.L.M., C.W., J.P., S.C.C. and E.J.F. analysed data; and S.L.M., C.W., J.P. and E.J.F. wrote the paper. All authors contributed to reviewing and editing the paper.

## Competing interests

The authors declare no competing interests.

## SUPPLEMENTARY INFORMATION

### Supplementary Data Captions

**Data S1.** Structural similarity, confidence metrics, and cluster assignments of AlphaFold3 predicted YntABCDE complexes. For each of the 3,500 predicted structures across seven ligand conditions, the table reports TM-scores relative to experimentally determined inward- and outward-facing YntBCDE conformations and open and closed YntA conformations, mean pLDDT, ipTM and pTM scores, pairwise ipTM scores between selected subunits, and conformational cluster assignments. Cluster sizes, the percentage of structures assigned to each cluster, and the identity of cluster representative structures are also provided. Clustering was performed on the Cα atoms of YntB and YntC of the YntABCDE complex using the GROMOS algorithm implemented in GROMACS (1, 2), with an RMSD cutoff of 0.2 nm (2 Å), following least-squares structural alignment. This resulted in the identification of four conformational clusters across the complete prediction ensemble, referred to within this table as ‘Inwards-open’, ‘Outwards-open’, ‘Outlier1’, and ‘Outlier2’.

**Data S2.** Structural similarity and confidence metrics of AlphaFold3 predicted YntA structures. For each predicted structure across the different ligand conditions, the table reports the random seed, model number, TM-scores relative to experimentally determined open and closed conformations of YntA, and mean predicted local distance difference test (pLDDT) scores.

**Table S1.** Data collection and refinement statistics for *Pm*YntA apo and Ni(L-His)-bound structures. *Values in parentheses refer to the highest-resolution shell*.

| **Statistic** | ***Pm*YntA apo<br>(PDB 43MK)** | ***Pm*YntA–Ni(L-His)<br>(PDB 43ML)** |
|---|---|---|
| **Data collection and processing** |  |  |
| PDB entry | 43MK | 43ML |
| Wavelength (Å) | 0.95373 | 0.98126 |
| Space group | C 1 2 1 | P 1 |
| Unit-cell dimensions |  |  |
| a, b, c (Å) | 230.088, 40.625, 53.141 | 54.928, 67.211, 68.513 |
| α, β, γ (°) | 90.00, 96.78, 90.00 | 89.81, 82.73, 84.99 |
| Mosaicity (°) | 0.22 | 0.08 |
| Resolution range (Å) | 45.89–1.58 (1.60–1.58) | 47.51–1.25 (1.27–1.25) |
| Total no. of reflections | 587,074 (26,053) | 908,555 (42,411) |
| No. of unique reflections | 67,852 (3,176) | 252,299 (11,666) |
| Completeness (%) | 99.7 (94.6) | 94.5 (88.1) |
| Redundancy | 8.7 (8.2) | 3.6 (3.6) |
| Mean I/σ(I) | 14.7 (1.5) | 10.9 (1.8) |
| CC1/2 | 1.000 (0.903) | 0.999 (0.820) |
| Rmeas (all I+ and I−) | 0.054 (0.873) | 0.048 (0.586) |
| Wilson B factor (Å<sup>2</sup>) | 22.18 | 12.75 |
| **Structure refinement** |  |  |
| Resolution range (Å) | 45.89–1.58 (1.61–1.58) | 45.30–1.25 (1.28–1.25) |
| Completeness (%) | 99.63 (96) | 94.49 (89) |
| No. of reflections, working set | 65,781 (4,539) | 250,276 (16,869) |
| No. of reflections, test set | 1,999 (138) | 2,002 (136) |
| Final Rcryst (Rwork) | 0.1769 (0.2825) | 0.1256 (0.1954) |
| Final Rfree | 0.2011 (0.3236) | 0.1404 (0.2158) |
| No. of modelled protein residues | 498 | 998 |
| **No. of non-H atoms** |  |  |
| Protein | 3,881 | 8,302 |
| Ions | 0 | 2 |
| Ligands | 0 | 44 |
| Waters | 379 | 1,094 |
| Total | 4,260 | 9,442 |
| **R.m.s. deviations from ideality** |  |  |
| Bond lengths (Å) | 0.007 | 0.007 |
| Bond angles (°) | 0.850 | 0.964 |
| **Average B factors (Å<sup>2</sup>)** |  |  |
| Protein | 29.66 | 17.54 |
| Ions | — | 10.37 |
| Ligands | — | 23.17 |
| Waters | 34.64 | 29.15 |
| **Ramachandran plot** |  |  |
| Favoured regions (%) | 96.98 | 97.18 |
| Outliers (%) | 0.20 | 0.00 |
| Rotamer outliers (%) | 0.25 | 0.57 |
| MolProbity clashscore | 2.74 | 1.76 |

**Table S2.** Cryo-EM data collection, processing, refinement and validation statistics for *Pm*Ynt(A)BCDE structures.

| **Statistic** | ***Pm*YntBCDE** | ***Pm*YntABCDE with ligands** | ***Pm*YntBCDE-Ni(II)** |
|---|---|---|---|
| **Data collection and processing** |  |  |  |
| PDB entry | 43MM | 45FY | 45FZ |
| EMDB entry | EMD-81990 | EMD-83238 | EMD-83239 |
| EM reconstruction method | Single particle | Single particle | Single particle |
| Microscope | TFS Krios | TFS Talos | TFS Krios |
| Image detector | Gatan K3 (6k x 4k) | FEI Falcon III (4k x 4k) | Gatan K3 (6k x 4k) |
| Magnification | ×73,000 (displayed as ×130,000 in EPU) | ×190,000 | ×73,000 (displayed as ×130,000 in EPU) |
| Voltage (kV) | 300 | 200 | 300 |
| Electron exposure (e-/Å<sup>2</sup>) | 76 | 31 | 79 |
| Defocus range (µm) | 1.2 | 1.2 | 1.2 |
| Pixel size (Å) | 0.65 | 0.74 | 0.65 |
| No. of initial particle images | 6,712,848 | 369,334 | 5,342,680 |
| No. of final particle images | 879,010 | 34,373 | 94,990 |
| Map resolution (Å) | 2.14 | 3.47 | 3.25 |
| FSC threshold | 0.143 | 0.143 | 0.143 |
| Recommended contour level | 0.1 | 0.3 | 0.07 |
| Box size | 384 | 384 | 448 |
| **Structure refinement and validation** |  |  |  |
| Initial model used (PDB code) | AlphaFold3 generated model | 43MK, 43MM | 43MM |
| Model-to-map correlation |  |  |  |
| CCmask | 0.8376 | 0.8008 | 0.8113 |
| CCvolume | 0.8000 | 0.7897 | 0.7732 |
| CCpeaks | 0.6459 | 0.5304 | 0.5722 |
| Model composition |  |  |  |
| Non-hydrogen atoms, total | 8,333 | 11,995 | 8,043 |
| Protein atoms | 7,902 | 11,940 | 8,042 |
| Ligand atoms | 0 | 55 | 1 |
| Water molecules | 431 | 0 | 0 |
| Modelled protein residues | 1,009 | 1,528 | 1,026 |
| Average B factors (Å<sup>2</sup>) |  |  |  |
| Protein | 27.47 | 92.18 | 56.29 |
| Ligand | Not applicable | 99.01 | 60.39 |
| Water | 31.42 | Not applicable | Not applicable |
| R.m.s. deviations |  |  |  |
| Bond lengths (Å) | 0.003 | 0.003 | 0.003 |
| Bond angles (°) | 0.532 | 0.679 | 0.598 |
| MolProbity score | 0.89 | 1.24 | 0.94 |
| Clashscore | 1.56 | 4.65 | 1.84 |
| Poor rotamers (%) | 0.24 | 0.79 | 0.23 |
| Ramachandran plot |  |  |  |
| Favoured (%) | 98.70 | 98.29 | 98.92 |
| Allowed (%) | 1.30 | 1.71 | 1.08 |
| Disallowed (%) | 0.00 | 0.00 | 0.00 |
| Overall Q-score | 0.695 | 0.481 | 0.521 |
| Overall atom inclusion | 0.946 | 0.631 | 0.845 |

**Table S3.**
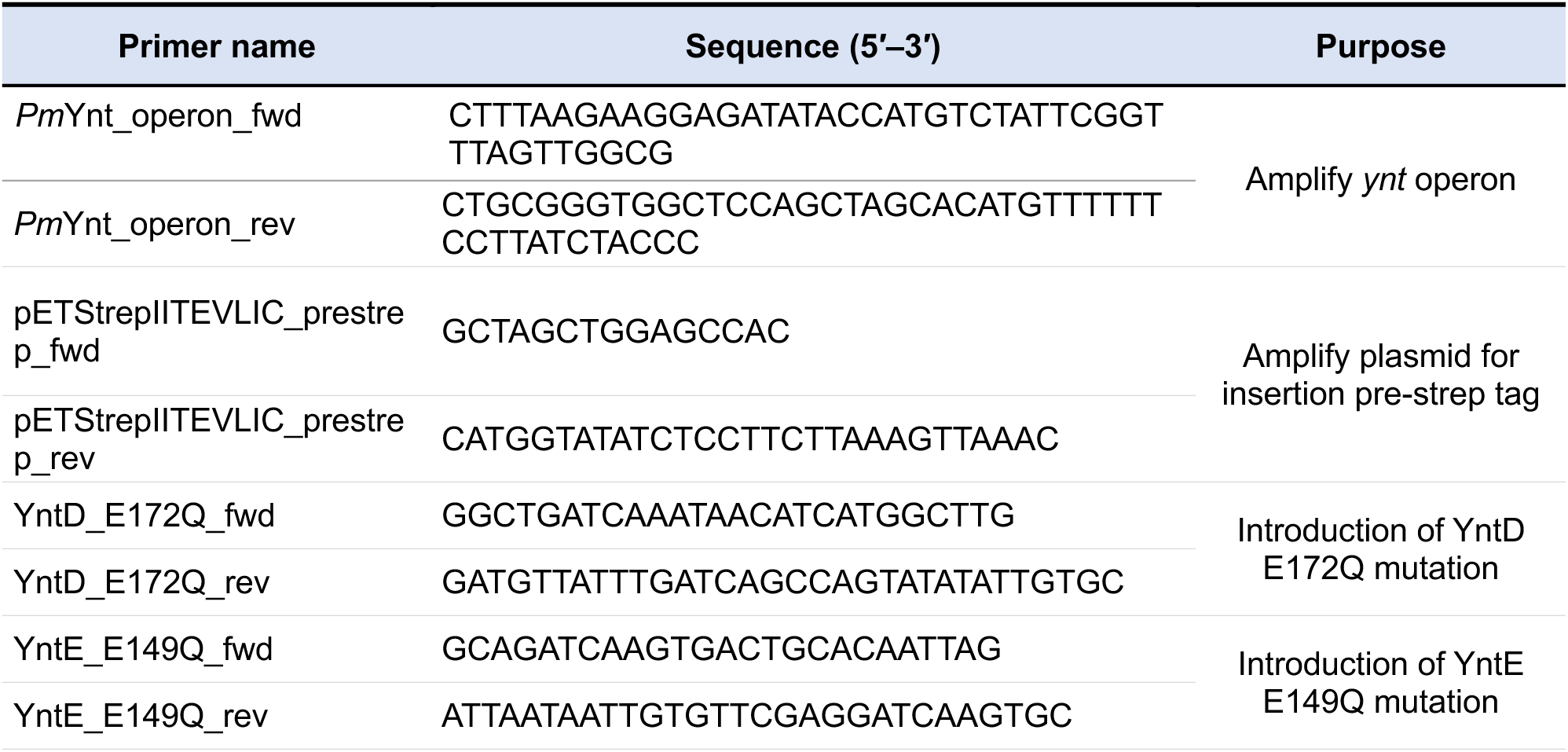
Primers used in this study.

**Figure S1.**
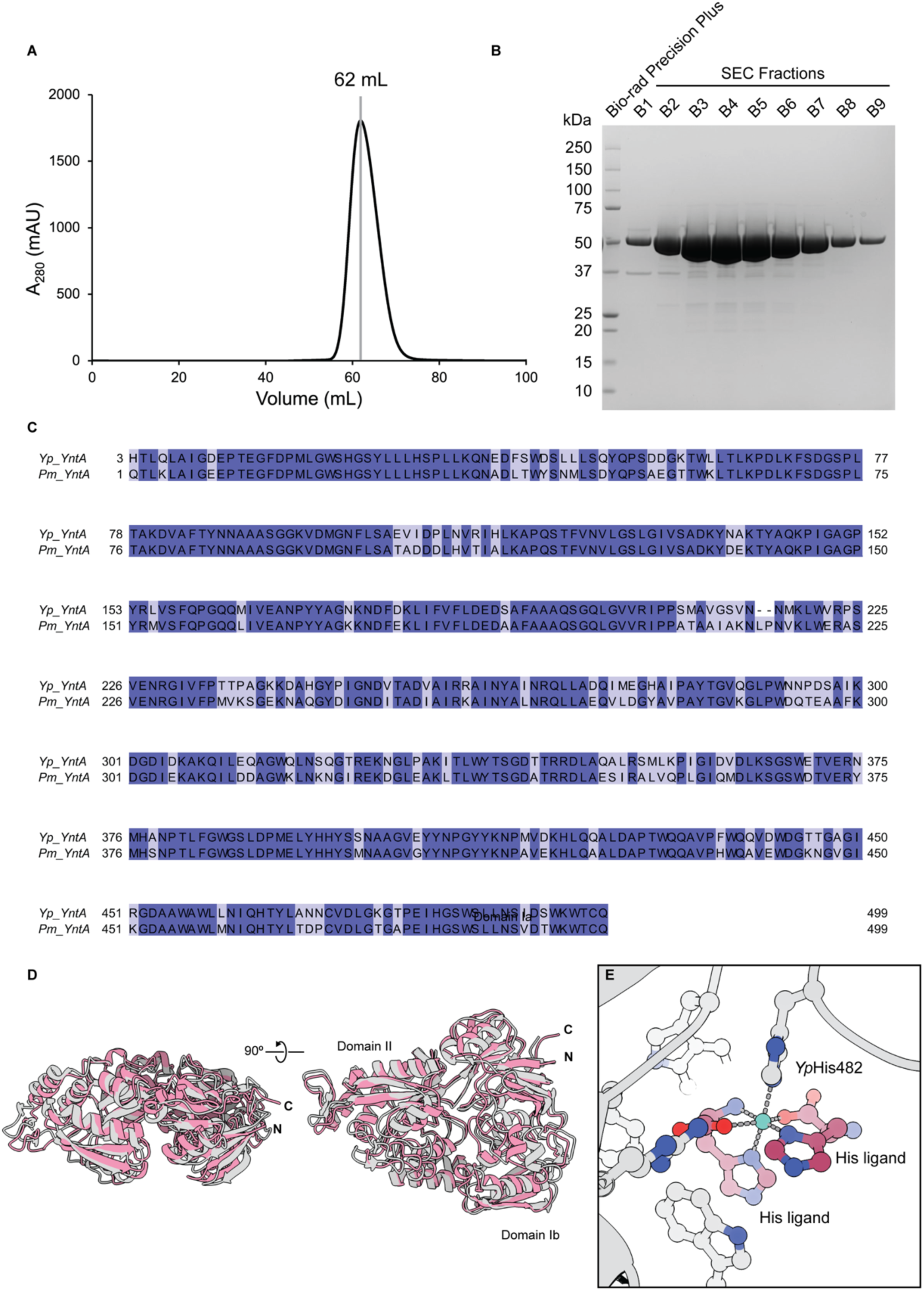
Purification of *Pm*YntA and sequence and structural comparison of *Pm*YntA with *Yp*YntA. (A) Size-exclusion chromatography (SEC) profile of purified *Pm*YntA, showing a major elution peak at 62 mL. (B) SDS–PAGE analysis of the SEC fractions (B1–B9), with the Bio-Rad Precision Plus Protein Standards shown in the leftmost lane. (C) Pairwise sequence alignment of YntA from *Proteus mirabilis* (*Pm*YntA) and *Yersinia pestis* (*Yp*YntA). The N-terminal periplasmic signalling sequence has been removed from the sequences. Residue conservation is indicated by blue shading, with the darker shade representing identical residues. (D) Structural superposition of Ni(II)-bound *Pm*YntA (pink) and *Yp*YntA (light grey; PDB: 4OFL), shown in two orientations related by a 90° rotation (RMSD 2.3 Å, 464 residues aligned). Domains Ia, Ib and II, together with the N- and C-termini, are indicated. (E) Close-up view of the Ni(II)-binding site of *Yp*YntA, showing the coordination of Ni(II) by His482 and two histidine ligands. The Ni(II) ion is shown as a teal sphere, and the coordinating residues and ligands are shown in ball-and-stick representation.

**Figure S2.**
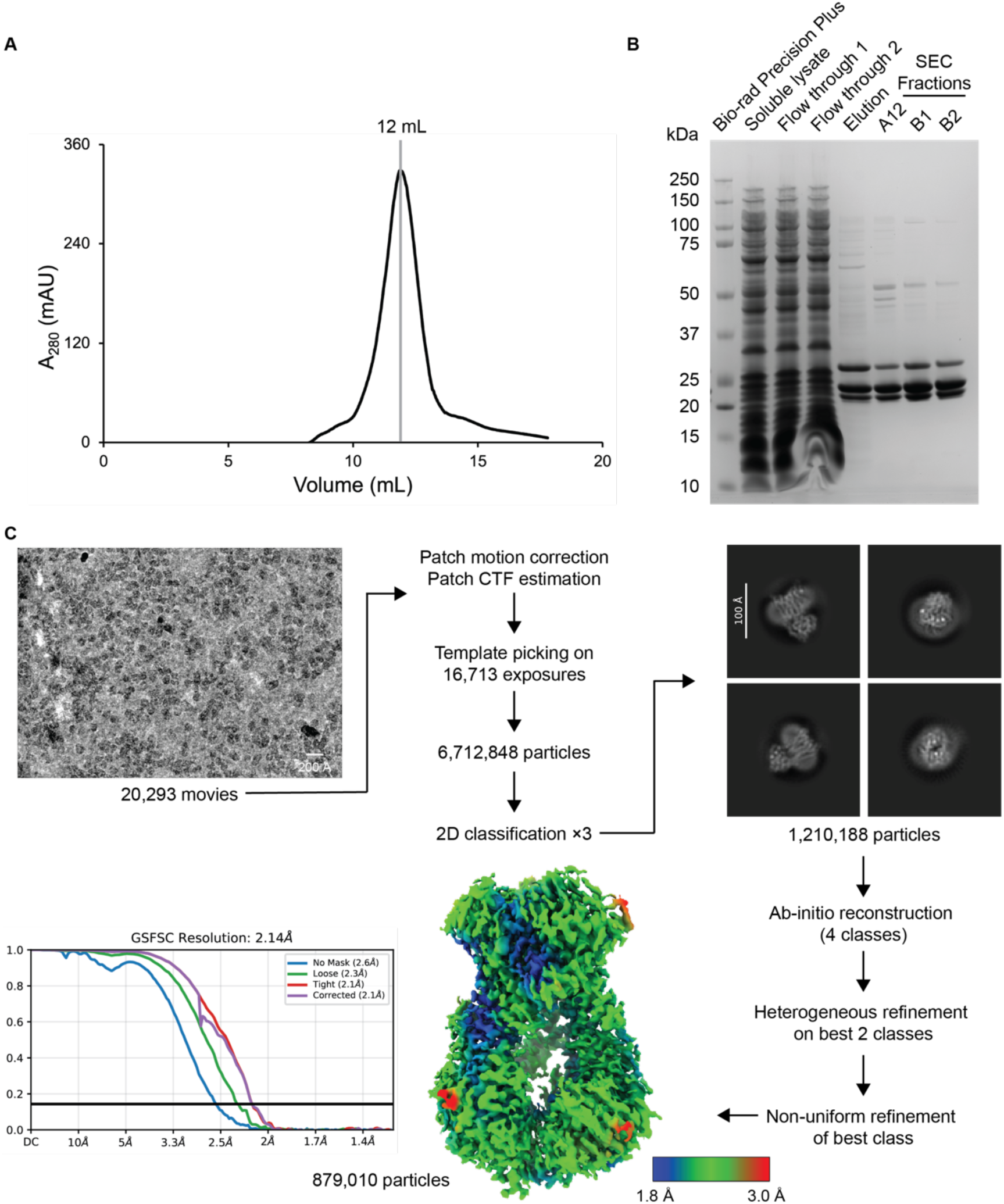
YntBCDE purification and structure determination. (A) SEC chromatogram of the YntBCDE purification with a Superdex 200 10/300 column showing a major elution peak at 12 mL. (B) SDS-PAGE analysis of samples taken throughout the purification. (C) Cryo-EM data collection and processing workflow. The refined map is coloured by local resolution.

**Figure S3.**
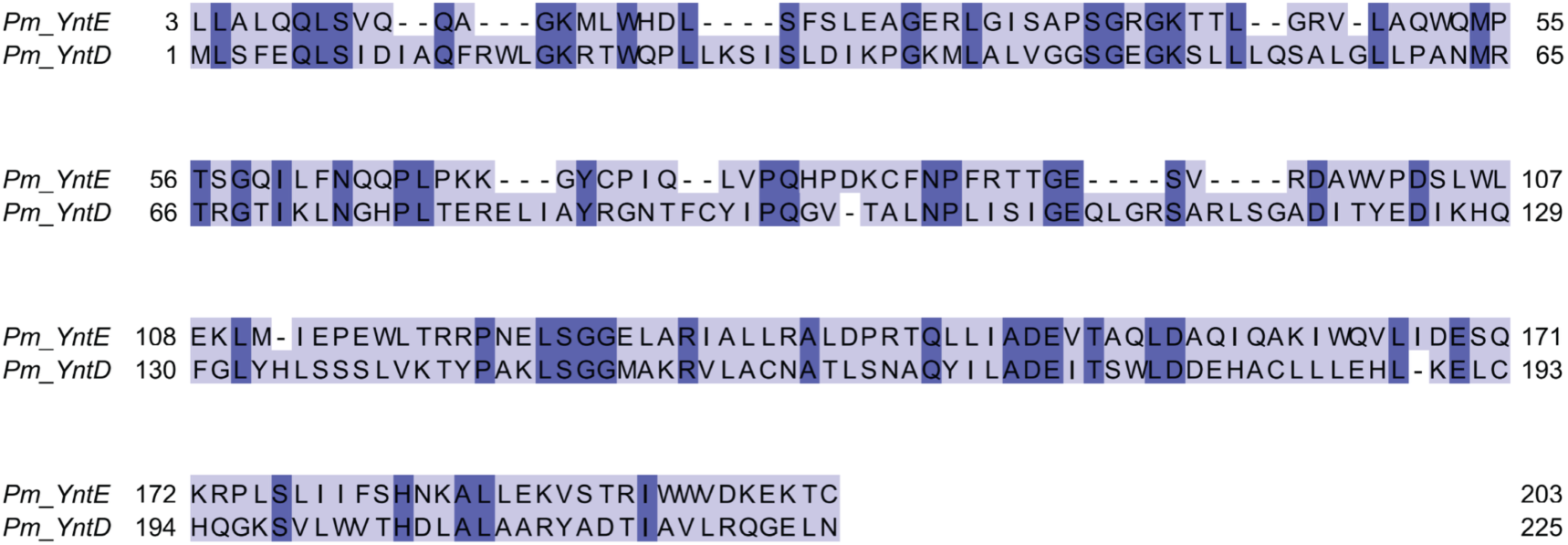
Sequence alignment of *Pm*YntD and *Pm*YntE. Pairwise local amino acid sequence alignment of the two nucleotide-binding subunits of the *Pm*YntBCDE transporter, *Pm*YntD and *Pm*YntE. Residue conservation is indicated by blue shading, with the darker shade representing identical residues. Gaps introduced during sequence alignment are indicated by dashes.

**Figure S4.**
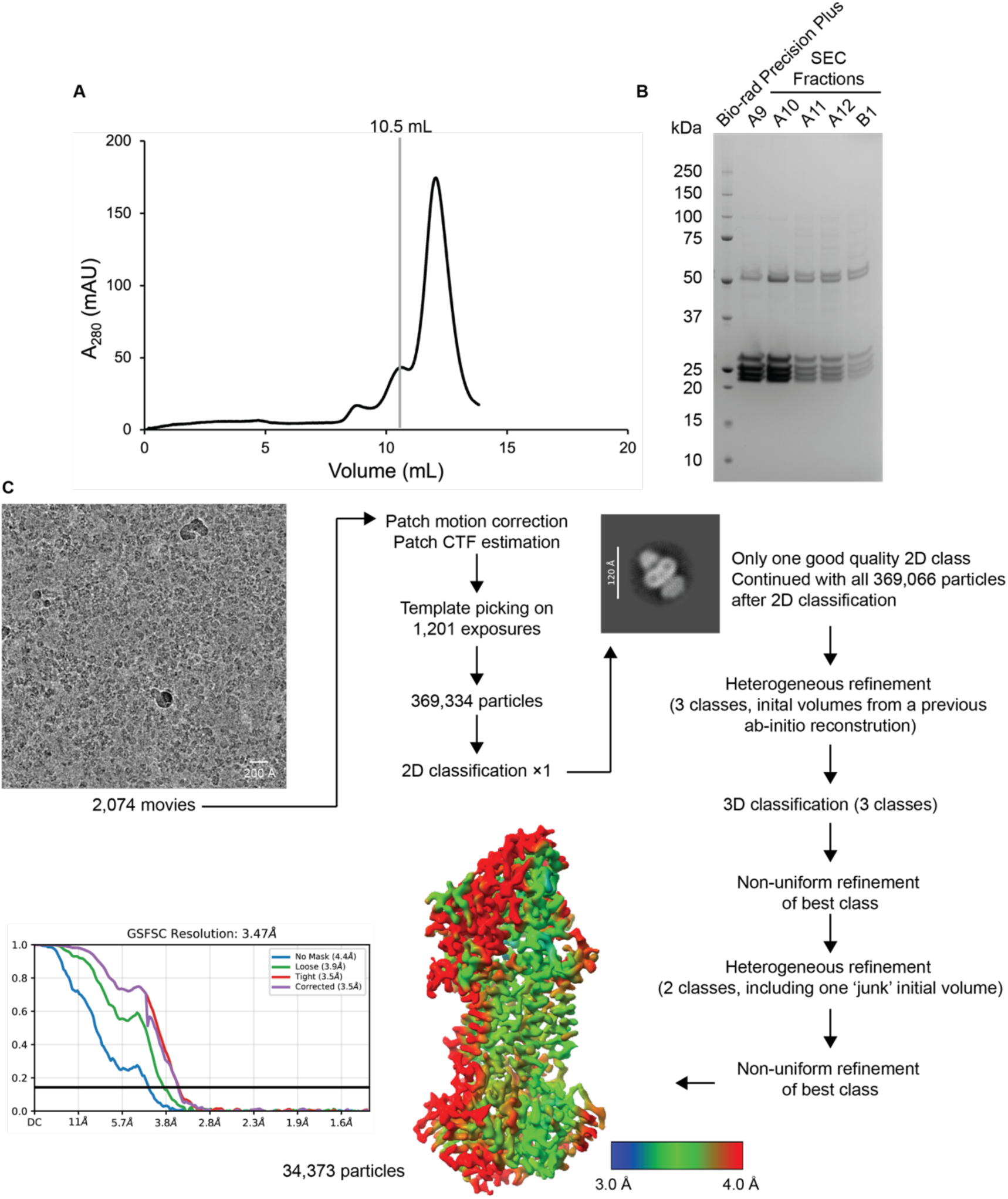
YntABCDE complex formation and structure determination. (A) SEC chromatogram of the YntABCDE purification on Superdex 200 10/300 column after complex formation showing a minor peak at 10.5 mL. (B) SDS-PAGE analysis of samples taken from the 10.5 mL SEC peak. (C) Cryo-EM data collection and processing workflow. The refined map is coloured by local resolution.

**Figure S5.**
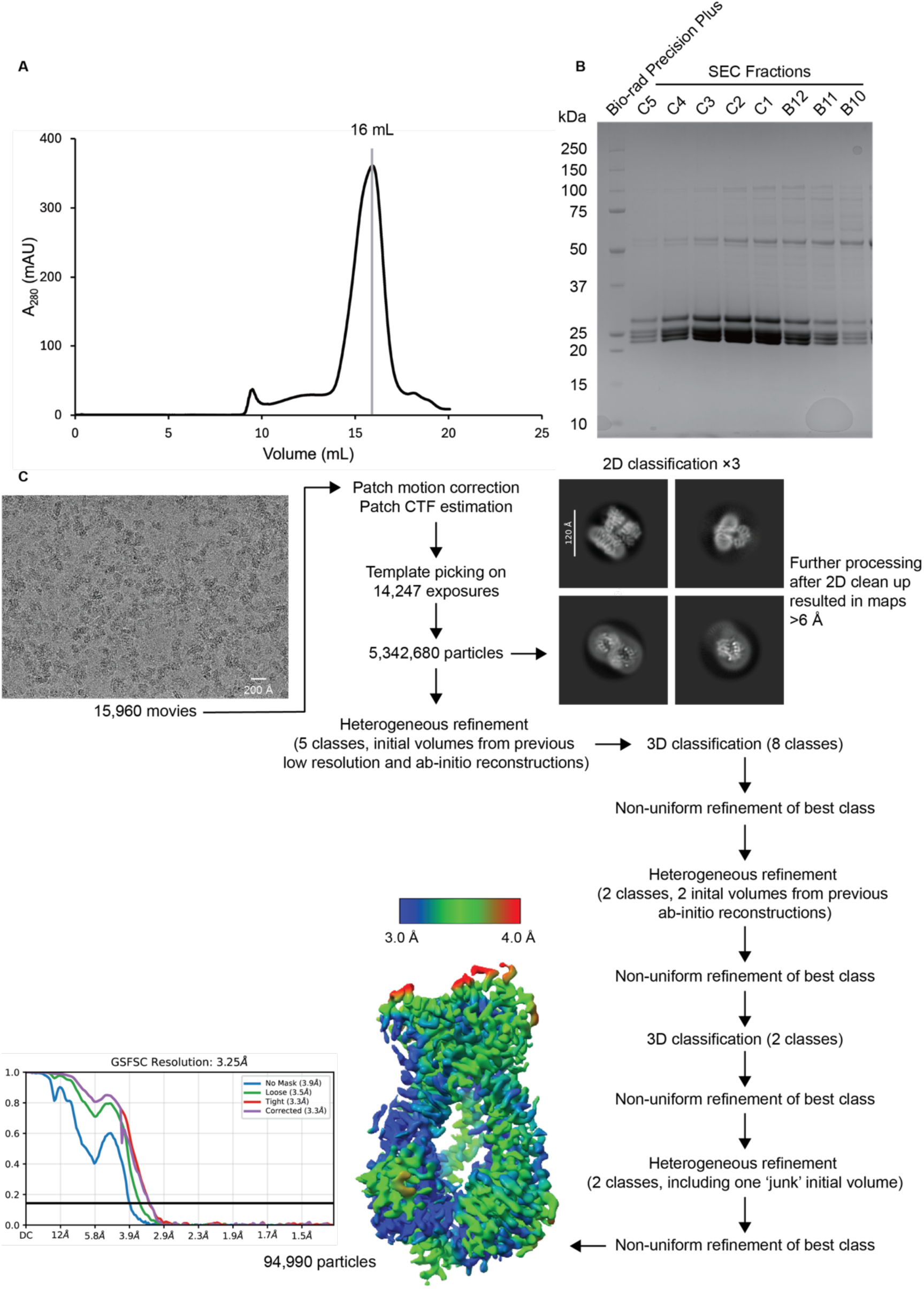
Purification and data processing leading to the YntBCDE-Ni(II) structure. (A) SEC chromatogram of the YntBCDE purification on a Superose 6 10/300 column showing a minor peak at 16 mL. (B) SDS-PAGE analysis of samples taken from the 16 mL SEC peak. (C) Cryo-EM data collection and processing workflow. The refined map is coloured by local resolution.

**Figure S6.**
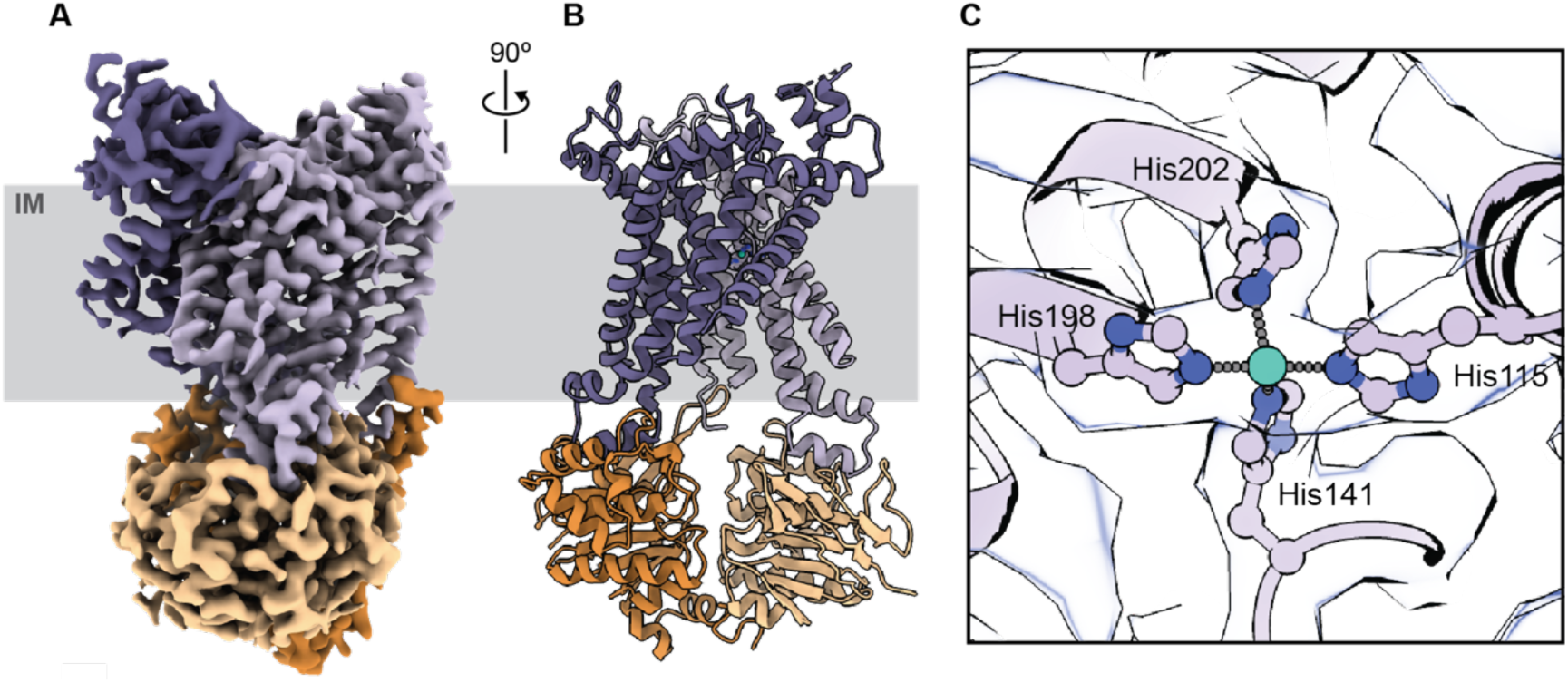
Cryo-EM structure of Ni(II)-bound YntBCDE. (A) Cryo-EM map of YntBCDE-Ni(II), with YntB and YntC coloured dark and light purple, respectively, and YntD and YntE coloured dark orange and wheat, respectively. (B) Cartoon representation of the corresponding structural model, with subunits coloured as in (A). The approximate position of the inner membrane (IM) is indicated by the grey shaded region. (C) Close-up view of the Ni(II)-binding site within the transmembrane region of YntBCDE. The Ni(II) is shown as a teal sphere and is coordinated by four histidine residues (His115, His141, His198 and His202), shown in ball-and-stick representation. Dashed lines indicate the coordination interactions between the Ni(II) and the histidine side chains.

**Figure S7.**
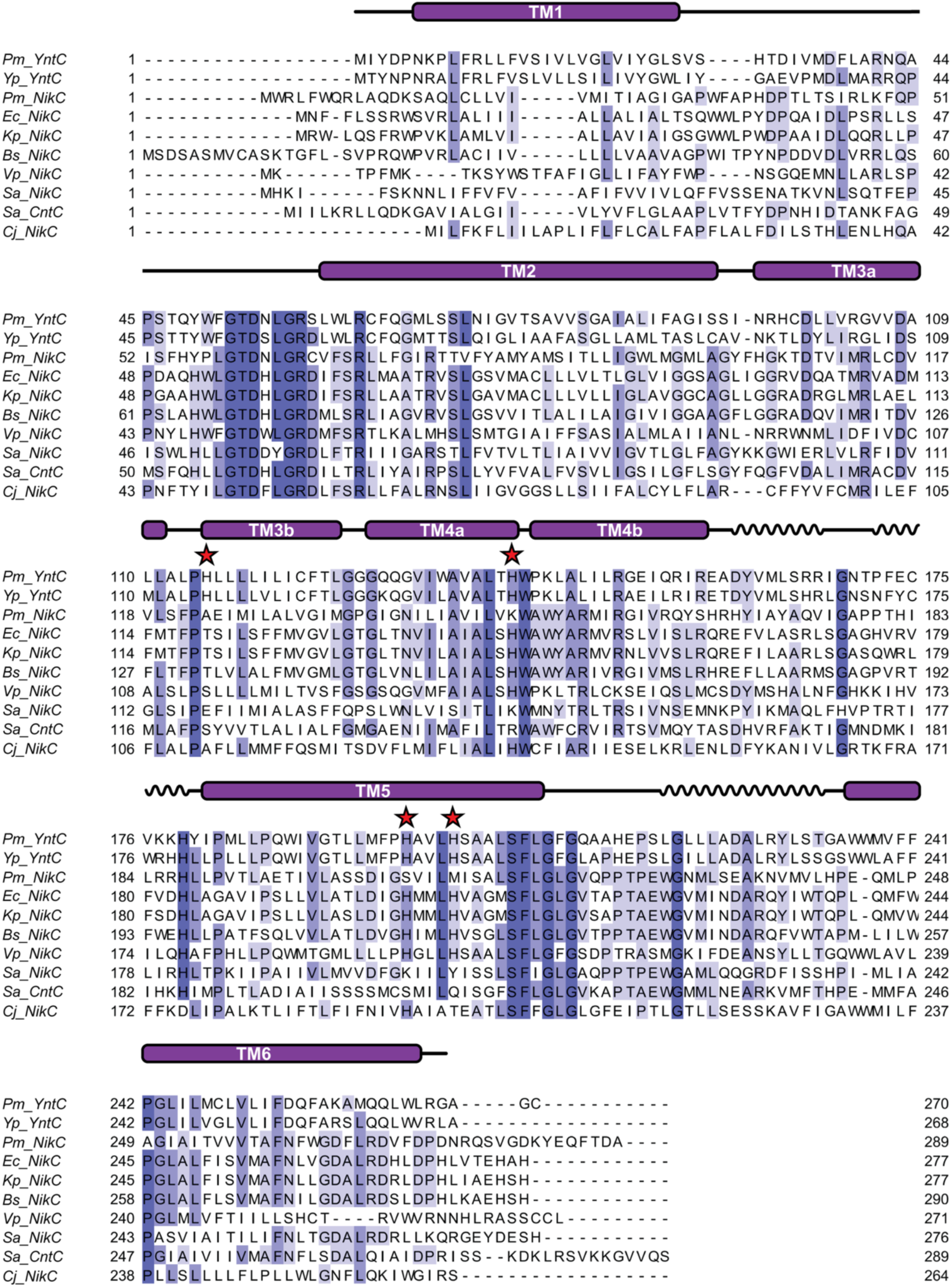
Multiple sequence alignment of YntC from previously identified Ni(II) ABC importers. Residue conservation is indicated by blue shading, with the darker shade representing conserved residues. The transmembrane helices of *Pm*YntC are indicated by purple bars above the alignment and labelled TM1–TM6, including the discontinuous helices TM3 (TM3a and TM3b) and TM4 (TM4a and TM4b). Red stars indicate the four histidine residues (His115, His141, His198 and His202) involved in Ni(II) coordination in *Pm*YntC. Gaps introduced during sequence alignment are indicated by dashes.

**Figure S8.**
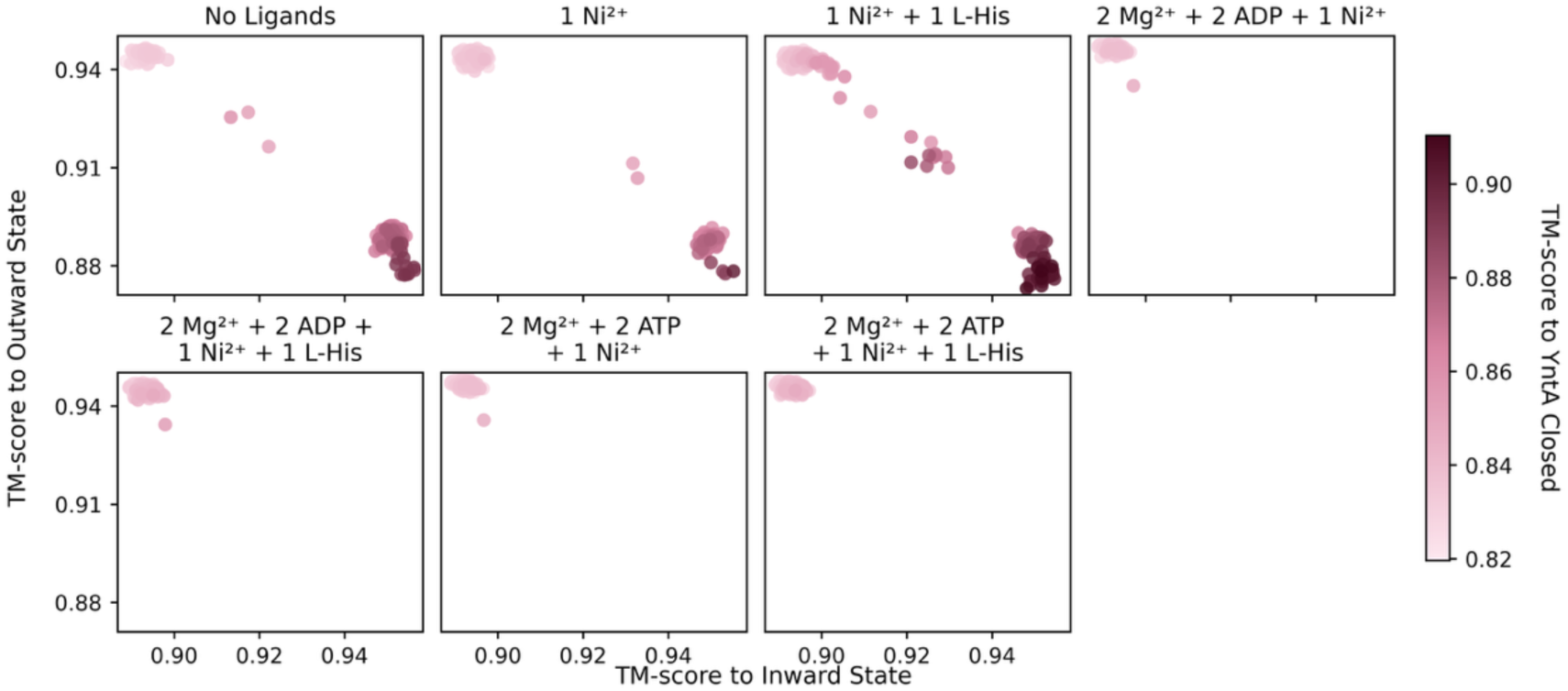
TM-score distributions of AlphaFold3 predicted structures of the YntABCDE complex, relative to experimentally determined inward- and outward-facing conformations. Data points are coloured according to the TM-score of YntA in each predicted complex relative to the experimentally determined closed conformation of YntA. Each subplot shows data from a different ligand condition.

**Figure S9.**
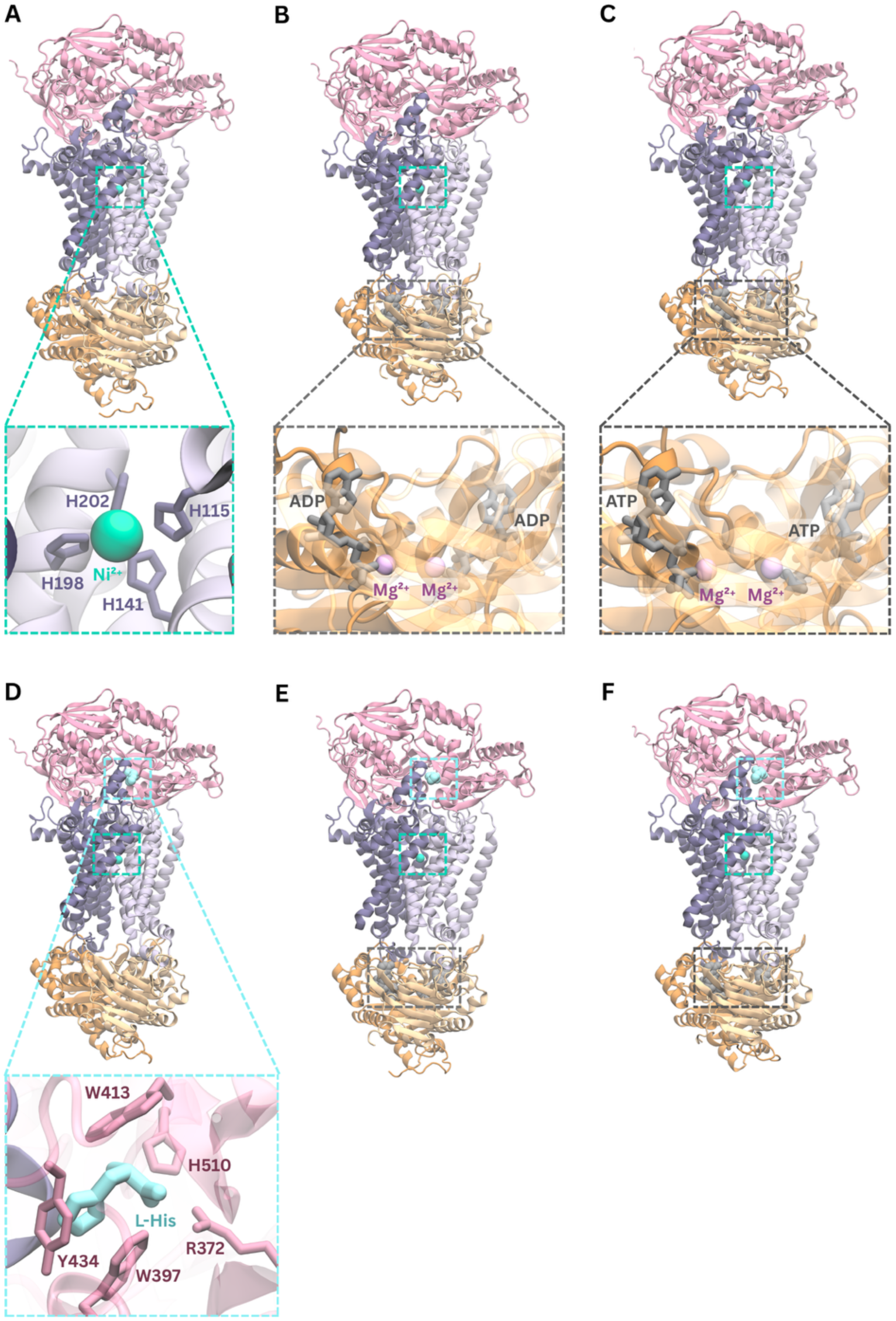
Predicted ligand-binding positions in AlphaFold3-generated structures of the YntABCDE complex. Ligand-binding positions were clustered across 500 predicted structures for each of the following conditions: (A) 1 Ni²⁺; (B) 2 Mg²⁺, 2 ADP, 1 Ni²⁺; (C) 2 Mg²⁺, 2 ATP, 1 Ni²⁺; (D) 1 Ni²⁺, 1 L-His; (E) 2 Mg²⁺, 2 ADP, 1 Ni²⁺, 1 L-His; and (F) 2 Mg²⁺, 2 ATP, 1 Ni²⁺, 1 L-His. A representative structure from the highest-ranked cluster is shown for each condition. YntA, YntB, YntC, YntD, and YntE are shown as pink, dark purple, light purple, orange, and yellow cartoons, respectively. Ni²⁺ ions are shown as blue spheres, L-His molecules as light blue van der Waals representations, Mg²⁺ ions as light pink spheres, and ADP and ATP molecules as grey van der Waals representations. Enlarged views highlight the predicted binding sites of Ni²⁺, ADP, ATP, and L-His.

**Figure S10.**
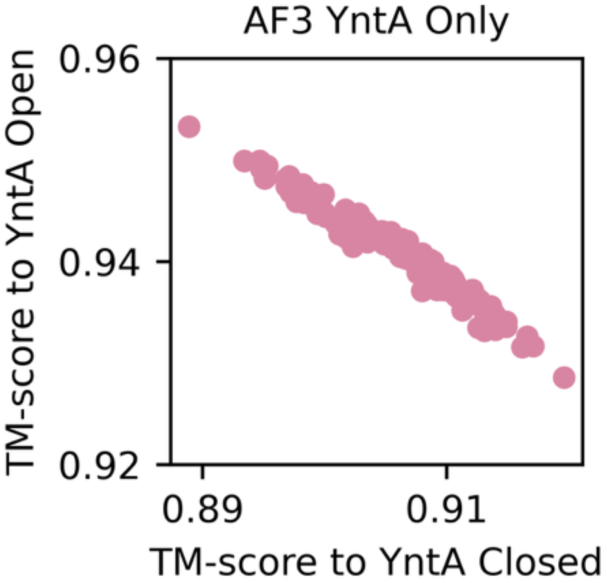
TM-score distributions of AlphaFold3 predicted structures of YntA relative to experimentally determined open and closed conformations of YntA.

### Supplementary Movie Captions

**Movie S1.** Morph between the open and closed crystal structures of *Pm*YntA. The Ni(II) coordinating residues, His23 and His482, are shown in ball and stick representation.

**Movie S2.** Morph between the outward-facing YntABCDE cryo-EM structure and the AlphaFold3 YntABCDE model with the most closed YntA.

## Notes

### Competing Interest Statement

The authors have declared no competing interest.

